# Dormancy strategy, dispersal, and environmental predictability regulate metacommunity diversity and stability across scales

**DOI:** 10.64898/2026.11.30.770367

**Authors:** Nathan I. Wisnoski

## Abstract

Dormant seed banks buffer against environmental variability, stabilize populations, and promote coexistence. Dormancy may be purely stochastic, a form of bet hedging, or cued by environmental conditions. How these strategies shape biodiversity and stability at larger scales is unclear, especially in metacommunities, where dispersal affects local and regional community dynamics and may modify the stabilizing properties of seed banks. I used a metacommunity model to evaluate how dormancy strategies regulate the scaling of diversity and stability. All strategies preserved diversity by reducing variance in (meta)population growth rates, but cued dormancy retained higher beta diversity under otherwise homogenizing dispersal. Bet hedging primarily stabilized metacommunities by reducing active population variability, whereas cues largely desynchronized species and stabilized seed banks. At high dispersal, dormancy counteracted dispersal-induced spatial synchrony. Cue reliability varied with noise color, so global changes in environmental autocorrelation may alter how dormancy strategies and dispersal stabilize metacommunities.

## Introduction

Dormancy, a reversible state of reduced metabolic activity, is a life-history strategy that reduces risk in fluctuating environments (Brown & Venable 1986; Evans & Dennehy 2005; Lennon *et al*. 2021; Saatkamp *et al*. 2014; Willis *et al*. 2014). Dormant life stages are often protected from the negative consequences of harsh environments, and consequently buffer populations against demographic losses during unfavorable environmental conditions. Because dormant propagules have elevated survival rates, they can accumulate into a seed bank of individuals that serves as a reservoir of taxonomic, genetic, and functional diversity in the community (De Stasio 1989; Plue *et al*. 2021; Shoemaker & Lennon 2018; Vandvik *et al*. 2016). Seed banks buffer population dynamics of different species across multiple generations, which can promote temporal niche partitioning among species in fluctuating environments. If species respond differently to environmental fluctuations (e.g., in emergence cues or niche optima), seed banks can contribute to species coexistence at the community level via the storage effect (Cáceres 1997; Chesson 2000; Johnson & Hastings 2022; Jones *et al*. 2024; Pake & Venable 1996).

The buffering effects of dormancy arise from the dormancy strategies that have evolved under different environmental regimes. In noisy or unpredictable environments, transitions to and from dormant states may be purely stochastic, such that, on average, dormancy is favored despite occasional losses. Stochastic transitions can enable bet hedging, where geometric mean fitness is maximized (by variance reduction) at the cost of arithmetic mean fitness (Evans *et al*. 2007; Evans & Dennehy 2005; García-Roger *et al*. 2014; Gremer & Venable 2014; Simons 2011; Starrfelt & Kokko 2012). In environments where temporal variation is more predictable, and less noisy, dormancy strategies have evolved to track environmental cues (Cáceres & Tessier 2003; Tonkin *et al*. 2017; Willis *et al*. 2014). Environmental cues can enable anticipatory transitions, where individuals transition into dormant states as environments begin to decline in quality (e.g., nutrient/temperature stress) or emerge from dormant states as environmental signals forecast favorable times (Hairston *et al*. 1990; Hairston & Munns 1984; Lennon *et al*. 2021; Mayfield *et al*. 2014; Ricci 2001). In contrast to anticipatory dormancy, responsive strategies monitor the environment and transition between dormant and active states at a slight lag behind environmental quality (Lennon *et al*. 2021). For environmental cues to be reliable transition indicators, however, they must be somewhat predictable or correlated with transitions in environmental favorability (Cohen 1967).

Dormancy can also influence patterns and processes at larger spatial scales, largely through interactions with other risk-reduction processes like dispersal (Cohen & Levin 1987; Rubio de Casas *et al*. 2015; Snyder 2006; Venable & Brown 1988; Venable & Lawlor 1980). Dormancy often covaries with dispersal, such that investment in one strategy often trades off with or enhances the other (Backlund *et al*. 2026; Brendonck *et al*. 2017; Buoro & Carlson 2014; Cenzer & M’Gonigle 2022; McEvoy 1984; Venable & Brown 1988). For example, investment in dormancy may obviate the need for dispersal in a spatially static but temporally variable environment, while dormancy may be disfavored relative to dispersal in a spatiotemporally dynamic landscape where species track ephemeral patches (Chen *et al*. 2020). Alternatively, dormancy seems to enhance dispersal capacities of individuals transported long distances in a dormant state (De Meester 2011; Havel & Shurin 2004; Locey *et al*. 2020), such as by animal dispersal vectors (Cai *et al*. 2026; Viana *et al*. 2016). Due to this connection with dispersal, dormancy not only plays a critical role in regulating local community dynamics, its effects can also scale up to shape metacommunity diversity at regional spatial scales (Holyoak *et al*. 2020; López-Allendes *et al*. 2024; Wisnoski *et al*. 2019; Wisnoski & Shoemaker 2022). Thus far, metacommunity models of dormancy have largely assumed fixed, stochastic emergence from seed banks (Wisnoski & Shoemaker 2022), but it is not clear how the broader range of dormancy strategies, such as cued emergence, might alter the effects of dormancy in metacommunities.

Furthermore, it is unknown how the stabilizing effects of dormancy in local communities scale up to influence stability at metacommunity scales. Metacommunity stability arises from the successive aggregation of stabilizing processes across multiple scales, e.g., from populations to communities to metacommunities (Lamy *et al*. 2021; Wang & Loreau 2014, 2016). At local scales, stability is enhanced by reductions in the variability of populations, as well as by reduced synchrony among species, which stabilizes communities via compensatory dynamics (Gonzalez & Loreau 2009; Loreau & de Mazancourt 2008, 2013). At regional scales, metapopulation stability is enhanced by reductions in the variability of local populations and by reduced spatial synchrony among populations (Wang *et al*. 2015), and metacommunity stability arises from reduced synchrony in regional species dynamics and by reduced spatial synchrony among communities (Wang *et al*. 2019; Wilcox *et al*. 2017; Wisnoski *et al*. 2023). This asynchrony among species and space dampens variability at the metacommunity scale. Dispersal plays a key role in regulating this spatial scaling of stability (Abbott 2011), and although dormant seed banks confer local stability, it is unclear how interactions between dispersal and dormancy affect the scales and pathways by which stability propagates through a metacommunity.

The present study investigates how dormancy strategies affect the spatial scaling of diversity and stability in metacommunities. Using simulation models, I address three main questions. First, how do different dormancy strategies (e.g., bet hedging or environmentally cued) influence the maintenance of diversity in predictable versus noisy environments? Second, how do the dormancy strategies differ in their stabilizing effects (via stability and synchrony) across scales of space and biological organization? Third, under what conditions do environmentally cued strategies confer more stability than purely stochastic dormancy strategies? Replicate simulations across a gradient of dispersal and contrasting environmental regimes revealed that all strategies conferred metacommunity diversity and could preserve diversity across spatial scales by reducing variance in (meta)population growth rates, but environmental cues were beneficial under more specific combinations of dispersal rates and environmental conditions. In general, bet hedging stabilized the active portion of the metacommunity, while cues stabilized seed banks and anchored populations in favorable habitats.

## Methods

The model is a metacommunity of seasonally active individuals with a bank of dormant propagules, where species compete in the active state and disperse across a spatiotemporally variable landscape (Fig. 1A). The three strategies of seed banks modeled include: a fixed emergence fraction (bet hedging), emergence in response to a predictable seasonal cue (anticipatory), and emergence in response to previously encountered conditions (responsive), which span a range of strategies favored under different environmental regimes (Lennon *et al*. 2021). Contrasting environmental regimes were simulated to include spatially synchronous or asynchronous environments among patches, and predictable or noisy signals within patches (Fig. 1B). Populations were censused once per time step, after emergence, in active or dormant states. Here, the analyses quantify how each strategy buffered growth and stabilized dynamics, not whether a strategy maximizes fitness. The main text focuses on results from spatially asynchronous environmental regimes, but results from spatially synchronous simulations are presented in the supplement (Figs. S1–S3).

**Figure 1.**
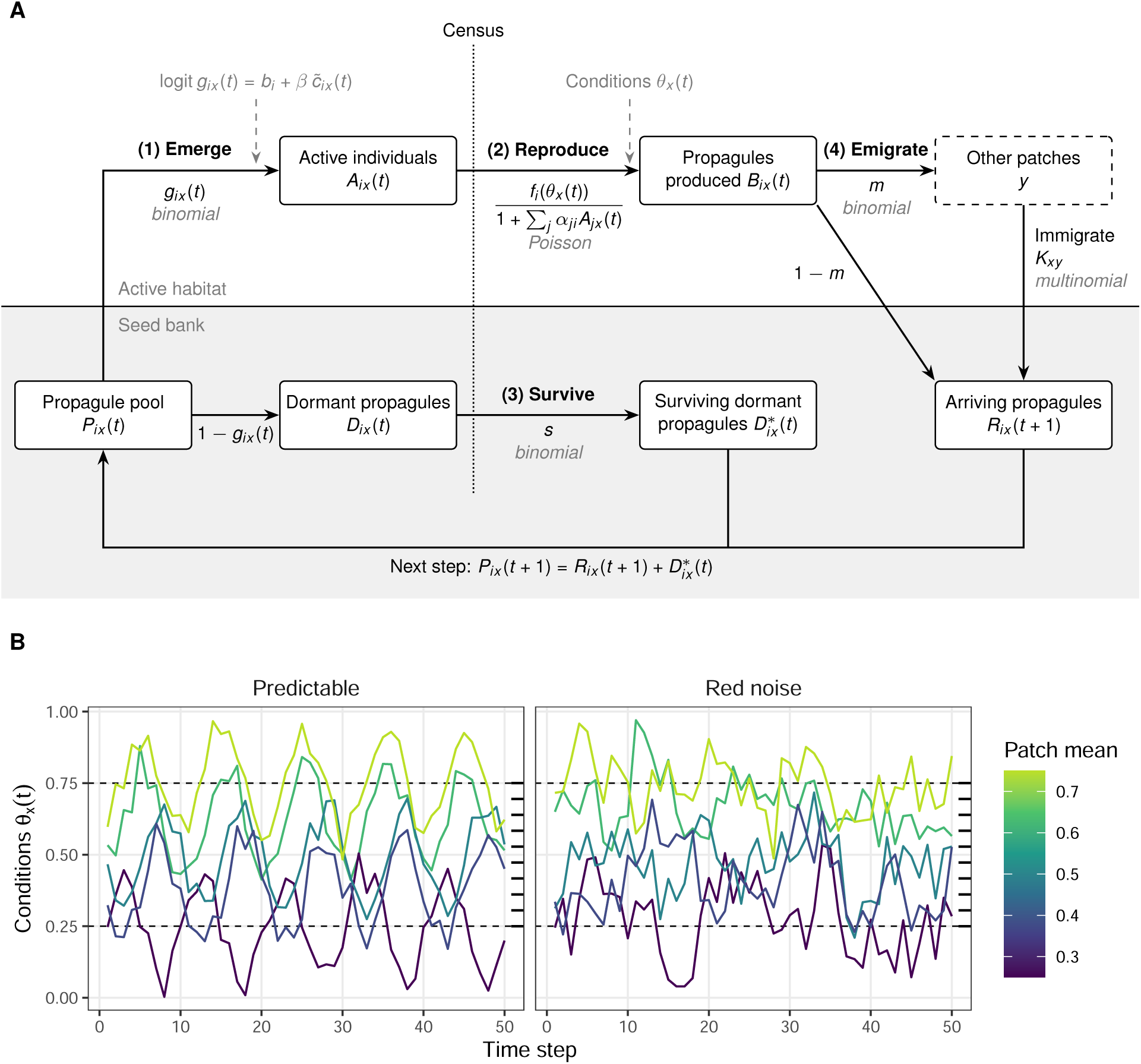
(A) Metacommunity model overview showing the life cycle with a seed bank and dispersal among patches. Individuals emerge from the propagule pool to become active individuals, which reproduce according to local environmental conditions; their offspring disperse following a spatially explicit dispersal kernel. Propagules that did not emerge and survived the seed bank combine with retained and immigrating propagules to form the propagule pool at the next time step. Demographic stochasticity is indicated on the life cycle. Dormancy strategy (stochastic vs. environmentally cued) is modulated by the parameters of a logit function. Census of the active and dormant metacommunity occurs after emergence. (B) Representative environmental dynamics used in the metacommunity simulations. Tick marks denote the species niche optima used in the simulations, which span the mean environmental conditions for patches in the model. For clarity, only five patches are displayed here, rather than the 100 patches of the simulation models. With spatially asynchronous dynamics, environmental regimes are either predictable in their periodicity and amplitude (before environmental stochasticity) or largely unpredictable due to red noise, which generates positive temporal autocorrelation (atop the spatial structure).

### Model description and dynamical equations

The metacommunity model tracks the active population, *A_ix_*(*t*), of species *i* in patch *x* over time *t*, and any corresponding dormant population in the seed bank, *D_ix_*(*t*), across the landscape in a spatiotemporally variable environment, *θ_x_*(*t*). There is a single active generation per time step, with overlapping generations possible only via the seed bank. A generation in the model proceeds in the following order: emergence from the seed bank, reproduction, survival in the seed bank, dispersal.

#### Environment

The local environment in patch *x* at time *t*, *θ_x_*(*t*), is driven by spatial heterogeneity in patch mean conditions, *θ̄_x_*, plus predictable periodic signal and stochastic noise

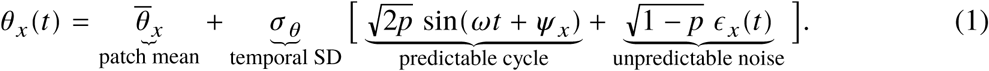

Local predictability occurs with angular frequency *ω* (cycle length 2*π*/*ω* = 10) and spatial synchrony with phase *ψ_x_*. Because 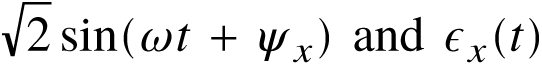 each have unit variance, conditions in every regime have temporal standard deviation *σ_θ_*, of which a fraction *p* of the variance is predictable.

Noise is first-order autoregressive and correlated among patches, such that

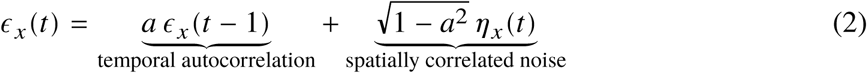

where ***η***(*t*) ∼ Normal (**0**, **C**) with 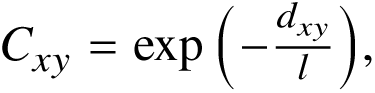 so that *C_xx_* = 1 and *ε_x_* has unit variance; *a* is the lag-one autocorrelation (noise color), and spatial synchrony is set by correlation length *l*.

In asynchronous, predictable environmental regimes, phases are distributed across the *M* patches in the metacommunity, where phases are assigned by rank of a spatially correlated random field 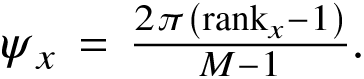 In the unpredictable regime patches are in phase and asynchrony comes from noise alone. In spatially synchronous regimes, all patches are also in phase, with or without noise.

#### Emergence

Emergence from the seed bank separates a population of starting propagules, *P_ix_*(*t*), into individuals that activate, *A_ix_*(*t*), and those that remain dormant, *D_ix_*(*t*). Individuals emerge with probability *g_ix_*(*t*),

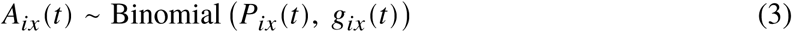

and, consequently,

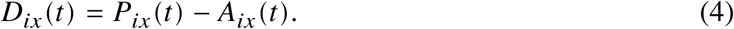

Probability of emergence, *g_ix_*(*t*), depends on both species-level emergence effort, *b_i_*, and responsiveness to the cue, *β*, where *c̃_ix_*(*t*) is the species’ standardized environmental cue in each patch, such that logit *g_ix_*(*t*) = *b_i_* + *βc̃_ix_*(*t*), with *c̃_ix_*(*t*) = (*c_ix_*(*t*) − *c̄_i_*) / sd(*c_i_*) standardized over all patches and time steps. The intercept, *b_i_*, was solved numerically for the *b_i_* that makes mean emergence over all patches and time steps equal to 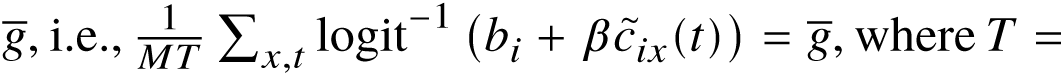 600 is the number of time steps in the generated environment. When *β* = 0, there is no effect of the cue on emergence, and the strategy is bet hedging. Anticipatory emergence involves a cue, *c_ix_*(*t*), that is based on the projected forecast of the upcoming environmental conditions (idealized expectation without environmental noise), where 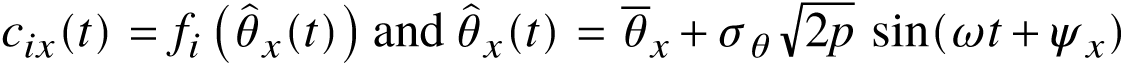 is the environment without noise. Responsive emergence occurs when the cue is based on the most recently encountered realized environment (i.e., including noise), such that *c_ix_(t) = f_i_ (θ_x_(t - 1))*.

#### Reproduction

Reproduction of new propagules, *B_ix_*(*t*), depends on species-specific responses to local environmental conditions *f_i_*(*θ_x_*(*t*)), competition mediated by a Beverton-Holt model, and demographic stochasticity

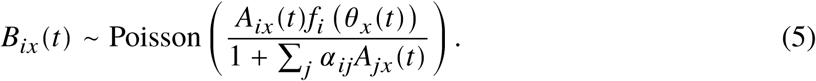

Species respond to the environment *θ* depending on their niches, where maximum fecundity *f*_max_ is decreased by a Gaussian function of the mismatch between environment in patch *x* and the species’ niche optimum *z_i_*

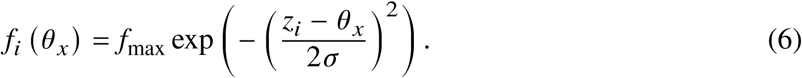

Competition occurs among individuals of every species, with *α_ij_* indicating the per capita effect of competition from species *j* on species *i*. Note that only active individuals, *A_jx_*(*t*), affect reproduction in the focal species, *A_ix_*(*t*). Demographic stochasticity occurs via the final draw from the Poisson distribution to obtain the realized births, *B_ix_*(*t*).

#### Survival

Survival in the seed bank acts on the propagules that did not emerge, *D_ix_*(*t*), where individual propagules survive with probability *s*, and D\**_ix_*(*t*) ∼ Binomial (*D_ix_*(*t*), *s*). Note that *D*^∗^*_ix_* is the number of dormant propagules that survive after they are censused at *D_ix_*(*t*).

#### Dispersal

Dispersal to new patches occurs through emigration and immigration and is mediated by a spatially explicit dispersal kernel. Emigrants, *E_ix_*(*t*), leave each patch with probability *m*, as *E_ix_*(*t*) ∼ Binomial(*B_ix_*(*t*), *m*). An emigrant from patch *x* lands in patch *y* ≠ *x* with probability

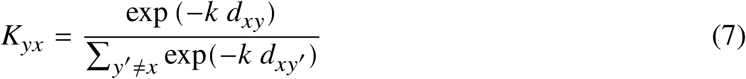

With *K_xx_* = 0, emigrants are pooled and assigned to patches simultaneously to determine immigrants, *I_ix_*(*t*),

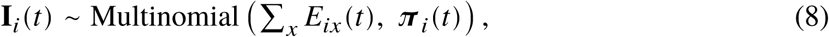

where **I***_i_*(*t*) = (*I_i_*_1_(*t*),…,*I_iM_*(*t*)) is the vector of patch-specific immigration per species *i* across *M* patches, and *π_iy_*(*t*) ∝ ∑*_x_ K_yx_E_ix_*(*t*), such that effective immigration scales with the dispersal kernel and number of emigrants per species. Dormant propagules do not disperse.

New propagules of species *i* in patch *x* after reproduction and dispersal

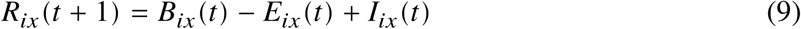

are added to surviving propagules in the seed bank to begin the next time step

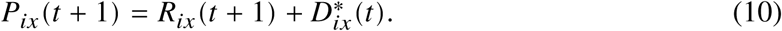

### Simulation setup and parameterization

The metacommunity model simulated *M* = 100 patches at distinct integer coordinates drawn uniformly on a 100 × 100 grid. The landscape was modeled as a torus, with Euclidean distances *d_xy_* between sites, such that there were no edge effects in the model. For the environment, patch mean conditions were evenly spaced on the interval [0.25, 0.75] and arranged as a spatially correlated random field (correlation length 10), with predictable fraction *p* = 0.9 (predictable regimes) or 0.1 (unpredictable regimes), angular frequency 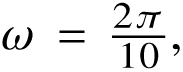 noise color *a* = 0 (white noise, predictable regimes) or *a* = 0.6 (red noise, unpredictable regimes; white and blue noise, *a* = 0 and *a* = −0.6, were also simulated), and noise correlation length *l* = 10 (asynchronous) or 5000 (synchronous). Conditions had a temporal standard deviation of *σ_θ_* = 0.13. At this setting, in the absence of competition, the best-adapted species in a patch produced at least one propagule per active individual (*f_i_*(*θ_x_*(*t*)) ≥ 1) in more than 99% of time steps under predictable variation and approximately 95% under unpredictable variation, so that favorable conditions were common enough for species to persist without a seed bank across most of the dispersal gradient, but unfavorable periods were frequent enough for dormancy to buffer populations. For each parameter combination, 10 replicates were run, where each replicate was one draw of the landscape, patch means, environmental dynamics, and competition matrix, so contrasts were paired within replicates.

Each simulation began with a metacommunity of *S* = 10 species, each with max fecundity *f*_max_ = 5. Niche optima were evenly spaced along the environmental gradient in the range [0.25, 0.75], and niche breadth *σ* = 0.1. Intraspecific competition *α_ii_* = 0.05 and interspecific competition *α_ij_* = 0.05 *u_ij_*, where *u_ij_* ∼ Uniform(0, 1) for *i* ≠ *j*, such that *α_ii_* > *α_ij_*; in other words, intraspecific competition was always stronger than interspecific, promoting local coexistence.

The dispersal rate *m* was varied over 20 values evenly spaced on a log scale from 10^−5^ to 1, with a kernel exponent *k* = 0.1. At this exponent, emigrants traveled an average of 19 units per dispersal event (90% of events spanned 4–42 units), such that neighboring patches (≈ 5 units apart) were within reach, whereas the most distant patches (≈ 70 units apart) were reachable only by rare long-distance dispersal. Seed bank treatments relied on manipulations of the emergence function, with survival in the seed bank *s* = 0.95. For no seed bank, *ḡ* = 1; for a bet-hedging seed bank, *ḡ* = 0.1; for environmentally cued seed banks, *ḡ* = 0.1 and *β* = 1.5, with anticipatory banks tracking the predictable part of the environment, *c_ix_*(*t*) = *f_i_*(θ̂*_x_*(*t*)), and responsive banks tracking the previous realized conditions, *c_ix_*(*t*) = *f_i_*(*θ_x_*(*t* − 1)). Because cued seed banks had realized emergence fractions that differed from *ḡ*, bet-hedging seed banks were also simulated at eight values of *ḡ* from 0.05 to 0.25, to serve as controls with the same realized emergence as the cued seed banks. All species in a metacommunity shared the same dormancy and dispersal strategy. To evaluate the sensitivity of the results to parameters held fixed in the main simulations, I ran a separate set of simulations in which one parameter at a time was changed from its main value while all others were held constant: the mean emergence fraction *ḡ* (0.3, 0.5), responsiveness to the cue *β* (0.5, 3.0), survival in the seed bank *s* (0.80, 0.99), and niche breadth *σ* (0.075, 0.15). These sensitivity simulations used asynchronous patches in predictable and red noise environments, with 5 replicates and 10 dispersal rates.

Communities were assembled by randomly seeding each local community with propagules where *R_ix_*(1) ∼ Poisson(0.5) + 1, so that each patch received at least one of each species. Assembly proceeded for 100 time steps, with dispersal among patches at each step, while holding each patch’s environmental condition at its long-term mean, *θ̄_x_*, to allow sufficient buildup of local communities fit to average patch conditions. Simulations continued with environmental fluctuations for a 300-step burn-in. Following the burn-in, the subsequent 300 time steps were recorded and analyzed for their metacommunity properties, described below.

### Analysis of simulated metacommunity dynamics

I assessed diversity at local and regional scales. Mean alpha diversity was calculated as the average number of species in each active local community (including empty patches), averaged over the 300 time steps; and gamma diversity was the total number of species present in the metacommunity at each time step, averaged over the recorded steps. Spatial beta diversity was calculated as the total variance of the Hellinger-transformed site-by-species matrix at each time point (Legendre & De Cáceres 2013), across occupied patches only (as Hellinger is undefined for empty communities), and averaged over time steps; beta diversity therefore describes compositional turnover among occupied patches, whereas empty patches are reflected in alpha diversity.

To determine how dormancy strategies and dispersal affected long-term persistence of species in the metacommunity, I analyzed population and metapopulation growth dynamics. At the local scale, I computed the temporal variance of the log growth rate of each species’ propagule pool, log (*P_ix_*(*t* + 1)/*P_ix_*(*t*)), over time steps in which the pool was present, for patches in which growth was defined in at least half of the recorded time steps, averaged across patches weighted by mean pool size. This variance indicates the degree to which temporal variation in growth reduced long-term geometric mean growth rates. A comparable calculation was also done at the metapopulation scale, log (∑*_x_ P_ix_*(*t* + 1)/ ∑*_x_ P_ix_*(*t*)), which accounts for spatial variation in growth.

To quantify the effects of different dormancy strategies on variability across scales, I partitioned metacommunity stability into stability and synchrony components (Wang *et al*. 2019). This partitioning yielded local population stability (1/*CV_S_*_,*L*_), regional metapopulation stability (1/*CV_S_*_,*R*_), aggregate community stability (1/*CV_C_*_,*L*_), and metacommunity stability (1/*CV_C_*_,*R*_). Each coefficient of variation divides a sum of temporal standard deviations by the mean total abundance of the metacommunity, *μ* (equivalently, a weighted average of the coefficients of variation of local populations, local communities, or metapopulations, each weighted by its share of *μ*): *CV_S_*_,*L*_ = ∑*_i_*_,*x*_ *σ_ix_*/*μ*, *CV_C_*_,*L*_ = ∑*_x_ σ_x_*/*μ*, *CV_S_*_,*R*_ = ∑*_i_ σ_i_*/*μ*, and *CV_C_*_,*R*_ = *σ*/*μ*. These quantities are related to one another, conceptually and mathematically, through synchrony terms that link scales of biological organization and space. Local species synchrony is the temporal coherence of species dynamics at the local scale, measured as the ratio of local community variability to local species variability, 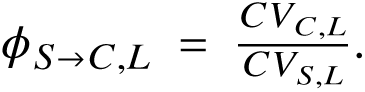 Regional species synchrony is the temporal coherence of species dynamics at the metacommunity scale, measured as the ratio of metacommunity variability to metapopulation variability, 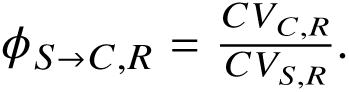 Spatial species synchrony is the spatial correlation in species dynamics among patches in the metacommunity, measured as the ratio of metapopulation to population variability, 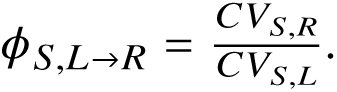 Finally, spatial community synchrony is the spatial correlation in community dynamics among patches, measured as the ratio of metacommunity variability to local community variability, 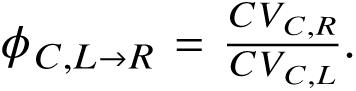 These stability and synchrony partitions were used to quantify the scales at which stability arises in a metacommunity.

To assess how environmentally cued dormancy strategies contributed to stability compared to purely stochastic seed banks, I calculated the ratio of each stability partition for the cued strategy relative to the value for bet-hedging dormancy with the same realized emergence (interpolated between bet-hedging seed banks; Supporting Information, Section S2), paired within replicate, regime, and dispersal rate, and averaged over the 10 replicates (mean ± 1 SE). These calculations were performed separately on the active community and the seed bank.

To evaluate the pathways by which dormancy altered the scaling of stability, I decomposed the difference in metacommunity stability between paired simulations (each dormancy strategy relative to no dormancy, and each cued strategy relative to bet-hedging dormancy) into additive contributions from population stability, asynchrony among species, and asynchrony among patches (Eq. S5). Simulations and analyses were run in R version 4.6.1 (R Core Team 2026), with packages and versions listed in Supporting Information, Section S3.

## Results

Seed banks maintained local and regional diversity across the dispersal gradient under both predictable and red noise environments (Fig. 2). The benefits of having a seed bank were more important than any specific strategy, especially at the lowest dispersal rates. However, dormancy strategy became more relevant as dispersal increased. Environmentally cued strategies (anticipatory and responsive) enhanced alpha diversity beyond bet hedging alone at low-to-intermediate dispersal in predictable environments, and at the highest dispersal rates in either environment. At the metacommunity scale, seed banks reduced spatial beta diversity at low-to-intermediate dispersal, but only environmentally cued dormancy preserved spatial beta diversity at high dispersal rates. Consequently, gamma diversity was always higher with a seed bank than without one, but at high dispersal rates, a bet-hedging approach was insufficient to counteract dispersal-induced diversity loss. Only cued responses preserved high gamma diversity across the full dispersal gradient. Under spatially synchronous environments with red noise, metacommunities without a seed bank had lower alpha, beta, and gamma diversity compared to spatially asynchronous environments (Fig. S1).

**Figure 2.**
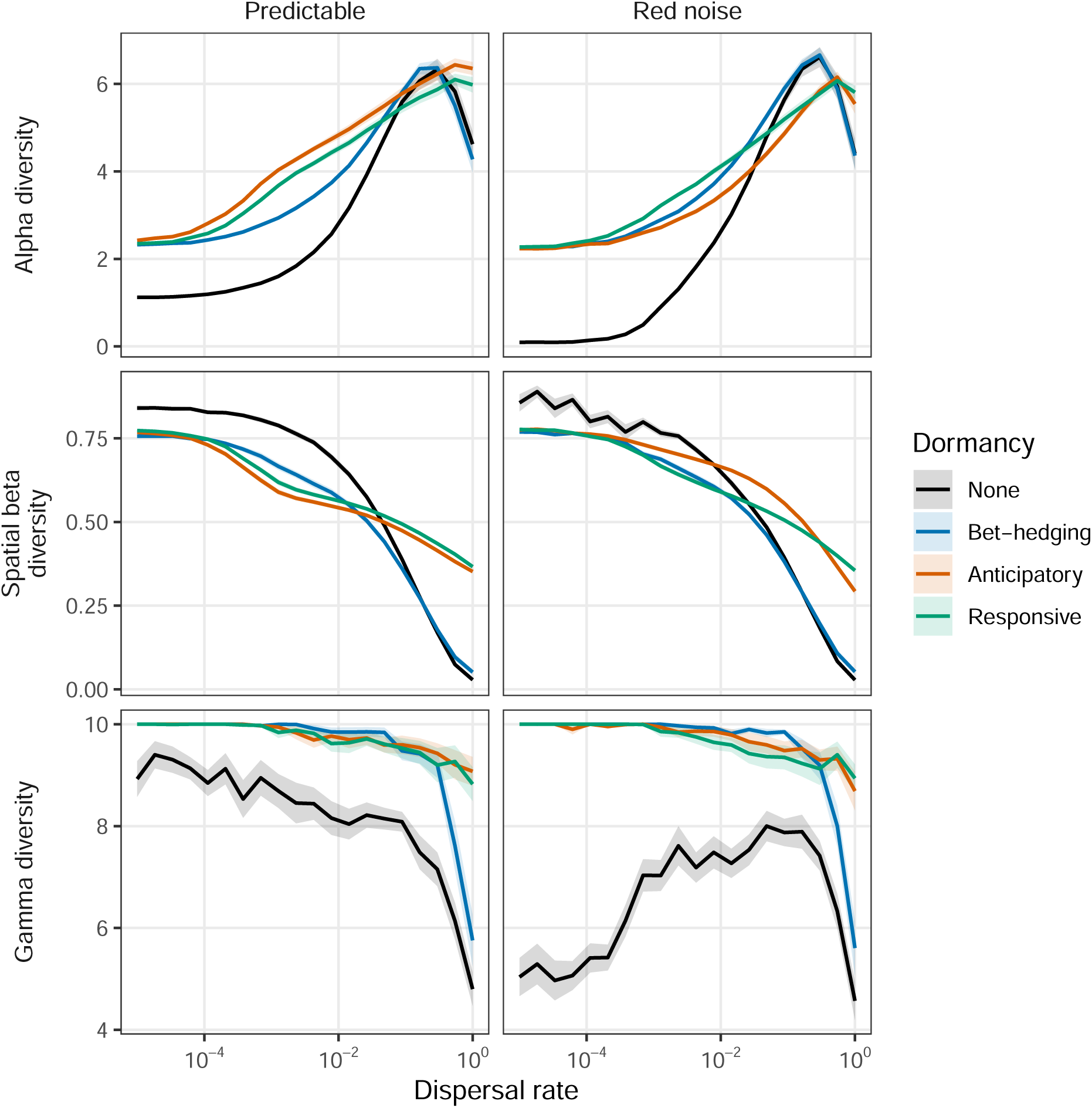
Diversity patterns in metacommunities with different dormancy strategies in predictable versus red noise environments. Alpha diversity was generally enhanced by the presence of a seed bank, while beta diversity depended on dispersal rate and dormancy strategy. Environmental cues decreased beta diversity at low dispersal and enhanced it at high dispersal, while bet hedging failed to counteract homogenizing dispersal. Consequently, all dormancy strategies maintained diversity for most of the dispersal gradient, except for bet hedging at the highest dispersal rates. Lines show means and ribbons ±1 SE across 10 replicates, for spatially asynchronous patches and the dispersal kernel (*k* = 0.1).

Each strategy substantially reduced the variance in population growth at local and regional scales (Fig. 3). Generally, bet-hedging dormancy provided the greatest reduction in growth rate variation at low dispersal rates, but anticipatory dormancy caused similar reductions in predictable environments. Responsive dormancy reduced variance more than anticipatory dormancy under red noise, but less than bet hedging. Although bet-hedging dormancy reduced growth variance over cued strategies, particularly in red noise environments, the effectiveness of bet hedging was eroded by higher dispersal rates. The dispersal-induced breakdown of bet hedging was most apparent at the metapopulation scale, where growth rate variance under bet hedging increased with dispersal and exceeded that under cued dormancy at the highest dispersal rates.

**Figure 3.**
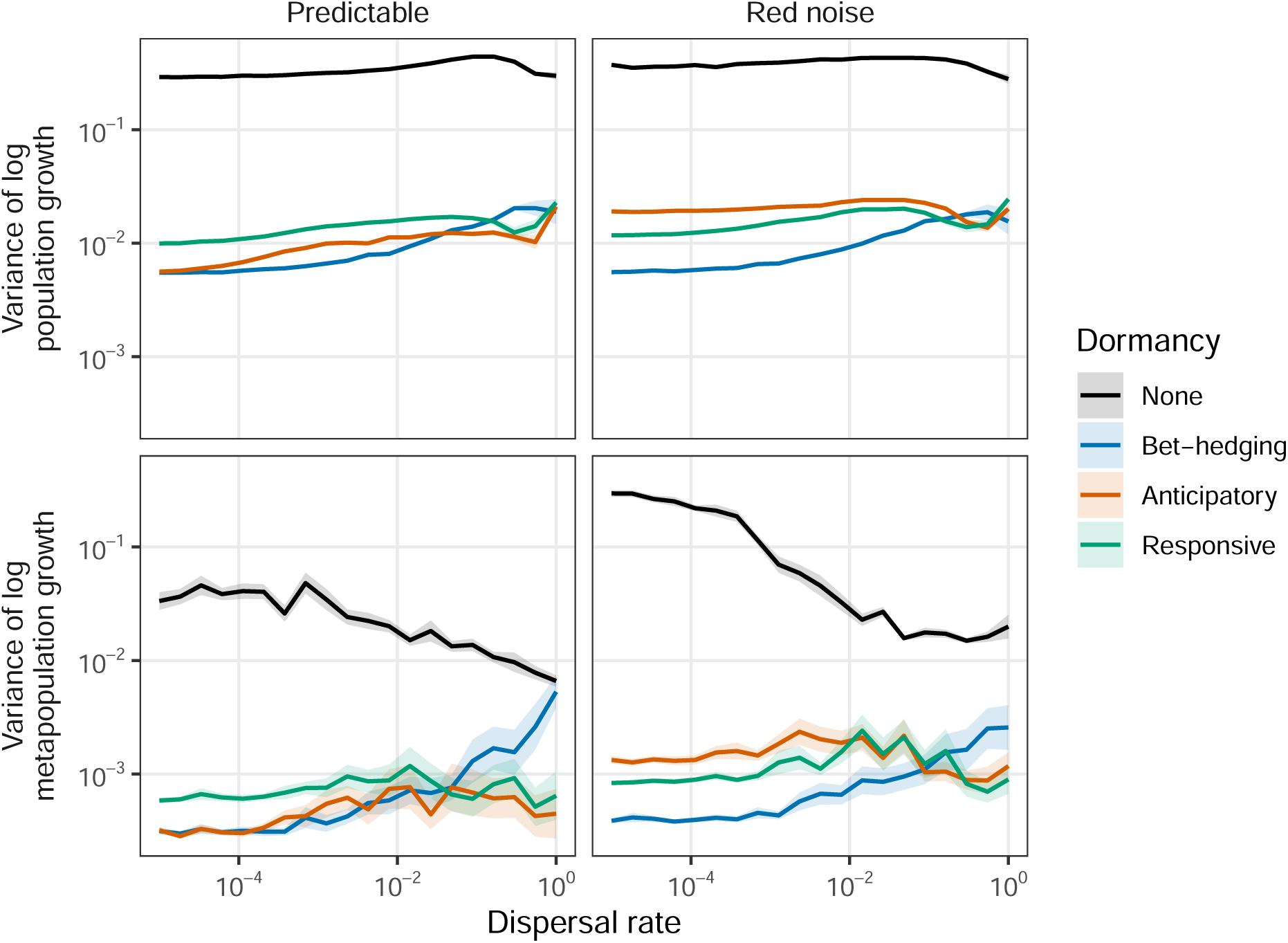
Dormancy reduced variance in growth rates in populations and metapopulations. Generally, population growth rates were more variable than metapopulation growth rates because metapopulation variability was reduced via spatial buffering effects of dispersal. However, dormancy strategies differed in their ability to further buffer growth rate variance. At the local scale, strategies were similar, but bet hedging reduced variance more than cued dormancy in red noise environments. At the metapopulation scale, all strategies reduced variance, but the buffering effects of bet hedging decreased at high dispersal rates compared to environmentally cued dormancy. Growth rate variance was computed over time steps in which a species’ propagule pool was present (see Methods). Lines show means and ribbons ±1 SE across 10 replicates, for spatially asynchronous patches and the dispersal kernel (*k* = 0.1).

All dormancy strategies were generally stabilizing at the metacommunity scale (Fig. 4). Bet-hedging dormancy conferred the highest stability at all levels of biological organization, and was the only strategy to do so across the full dispersal gradient. In contrast, environmentally cued dormancy varied in its stabilizing properties relative to metacommunities without dormancy, and in how stability scaled up to the metacommunity. At the local scale, cued dormancy decreased population stability in predictable environments (because transitions tracked environmental fluctuations), but stabilized populations under red noise, except at the highest dispersal rates. Community stability was enhanced by cued dormancy at intermediate dispersal rates in predictable environments, and at all but the highest dispersal rates in red noise environments. In predictable environments, cued dormancy destabilized metapopulations at low dispersal rates, but weakly stabilized them at higher dispersal. Anticipatory dormancy weakly stabilized metacommunities while responsive dormancy transitioned from destabilizing to stabilizing effects along the dispersal gradient. In red noise environments, cued dormancy stabilized both metapopulations and metacommunities, most strongly at low dispersal rates. When patches fluctuated synchronously, removing spatial insurance, dormancy contributed more to metacommunity stability. In predictable, spatially synchronous environments, bet-hedging dormancy stabilized metacommunities about twice as much as with asynchronous patches, relative to no dormancy, largely by desynchronizing dynamics among patches (Fig. S2).

**Figure 4.**
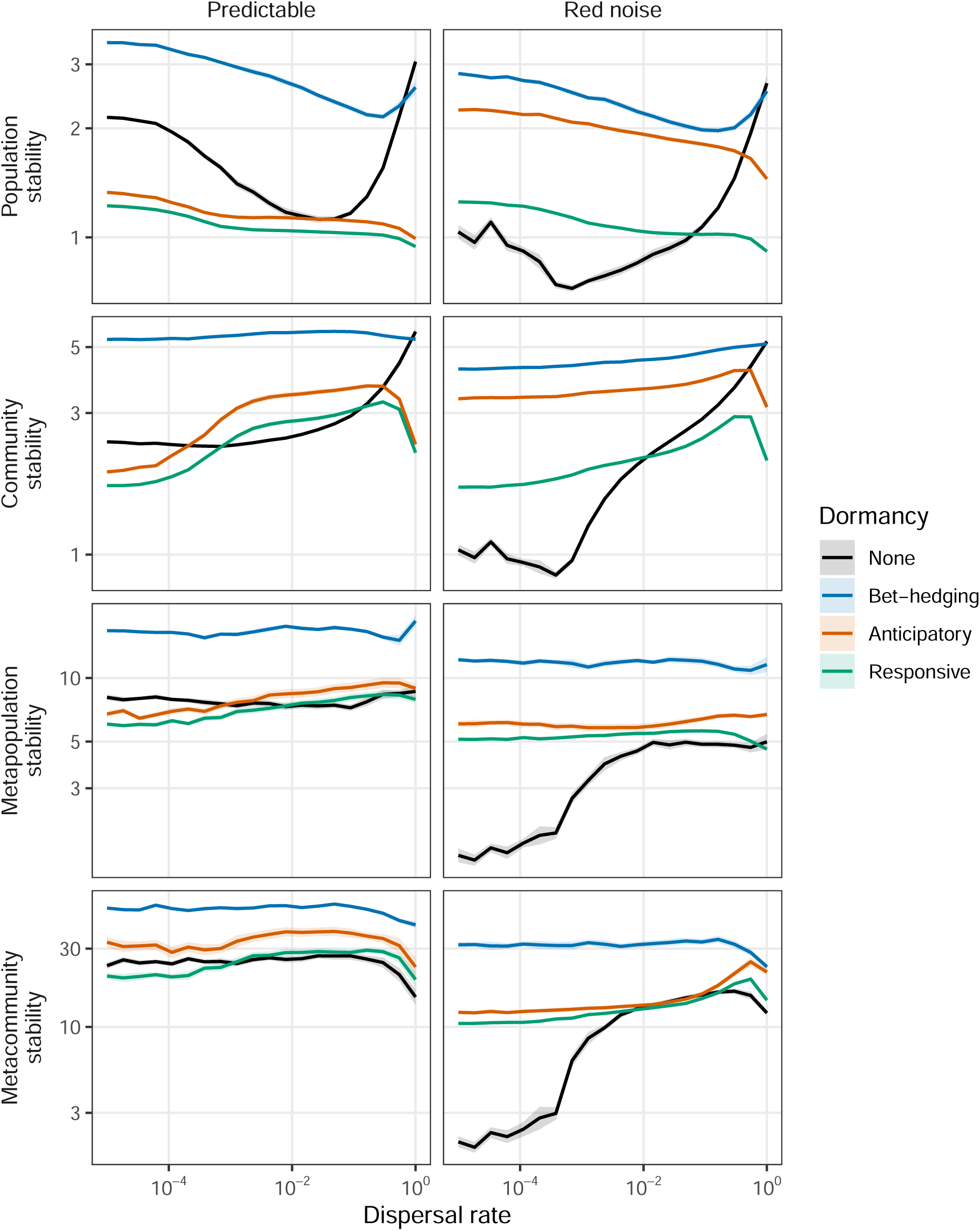
Stability at different scales for metacommunities with different dormancy strategies under predictable and red noise environments. Bet hedging generally enhanced stability at every scale, across the dispersal gradient, in both environments. Environmentally cued dormancy was more scale- and environment-dependent. Cued dormancy made populations less stable in predictable environments, but typically stabilized populations in red noise environments except at the highest dispersal rates. Cues also stabilized communities in both environments, but across narrower dispersal rates in predictable environments. Cued dormancy weakly affected metapopulation stability in predictable environments, but greatly enhanced it at low dispersal rates in red noise environments. Metacommunity stability benefited from anticipatory cues in both environments, and responsive cues in red noise environments, but primarily at low and high dispersal rates. Lines show means and ribbons ±1 SE across 10 replicates, for spatially asynchronous patches and the dispersal kernel (*k* = 0.1).

Dormancy also stabilized metacommunities by reducing synchrony across biological and spatial scales (Fig. 5). In predictable environments, dormancy reduced local species synchrony as well as regional species synchrony, especially at lower dispersal rates and for anticipatory dormancy. In red noise environments, all dormancy strategies reduced species synchrony at low dispersal rates and increased local and regional species synchrony at intermediate dispersal. Cued dormancy also reduced regional species synchrony at the highest dispersal rates. Under red noise, anticipatory dormancy increased spatial synchrony of species and communities relative to other strategies at all but the highest dispersal rates, and relative to no dormancy at intermediate dispersal rates. At high dispersal rates, dormancy counteracted spatial synchrony at the species and community levels, but dormancy also reduced spatial synchrony at low dispersal rates, especially in red noise environments. When considering the relative contributions of stability and asynchrony across scales, bet hedging stabilized metacommunities mainly by stabilizing populations, but at the highest dispersal rates, asynchrony among patches contributed more, shifting the main route from buffering populations to desynchronizing patches. In predictable environments, cued dormancy made populations less stable than no dormancy but stabilized metacommunities through asynchrony among species and among patches (Fig. S4).

**Figure 5.**
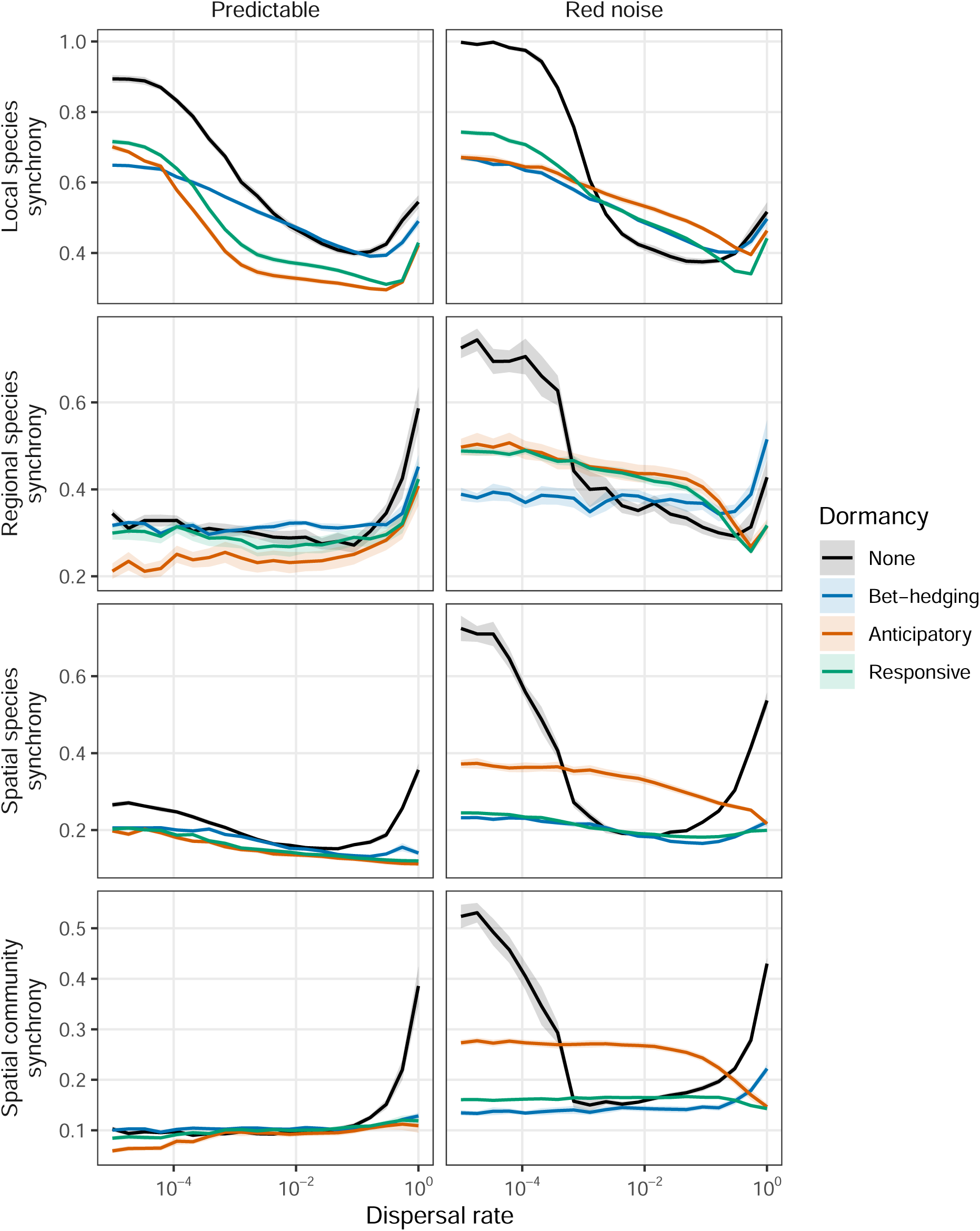
Synchrony at different scales in metacommunities with different dormancy strategies in different environments. The stabilizing effects of dormancy arose in part from reductions in synchrony. Dormancy reduced synchrony among species within local communities, and among species at the metacommunity scale, but these effects primarily occurred at low and high dispersal rates in red noise environments. Dormancy generally reduced spatial synchrony of species and communities in both environments, especially at homogenizing high dispersal rates, but under red noise, anticipatory dormancy increased spatial synchrony of species and communities at intermediate dispersal rates. Synchrony here is measured on the active metacommunity. Lines show means and ribbons ±1 SE across 10 replicates, for spatially asynchronous patches and the dispersal kernel (*k* = 0.1).

Strategies differed in how they regulated stability in the metacommunity through active individuals or the dormant seed bank (Fig. 6). In predictable environments, environmentally cued dormancy was more stabilizing than bet hedging for communities, metapopulations, and metacommunities at intermediate-to-high dispersal rates, but only in the seed bank. At low, but not the lowest, dispersal rates, cued seed banks were less stable than bet-hedging seed banks at the metacommunity scale. In red noise environments, responsive seed banks provided additional stability in dormant communities and metacommunities across the whole dispersal gradient, whereas anticipatory seed banks stabilized the dormant metacommunity only at dispersal rates above about 10^−2^. Under red noise, anticipatory dormancy slightly stabilized dormant populations across the gradient, and responsive dormancy stabilized dormant metapopulations. Because each cued seed bank was compared against bet-hedging dormancy with the same realized emergence, these benefits reflect the timing of propagule emergence rather than seed bank size (Supporting Information, Section S2), and they held with synchronous patches (Fig. S3). Cued dormancy stabilized seed banks mostly by enhancing asynchrony among species (Fig. S5). The additional stability that responsive dormancy conferred on seed banks occurred under red noise, which carries an environmental signal. Under white or blue noise, responsive seed banks lost their advantage over bet-hedging seed banks, whereas anticipatory seed banks retained an advantage at high dispersal rates (Fig. S6). Thus, bet-hedging and environmentally cued dormancy strategies stabilized metacommunities at different scales, and by operating differently on active and dormant individuals.

**Figure 6.**
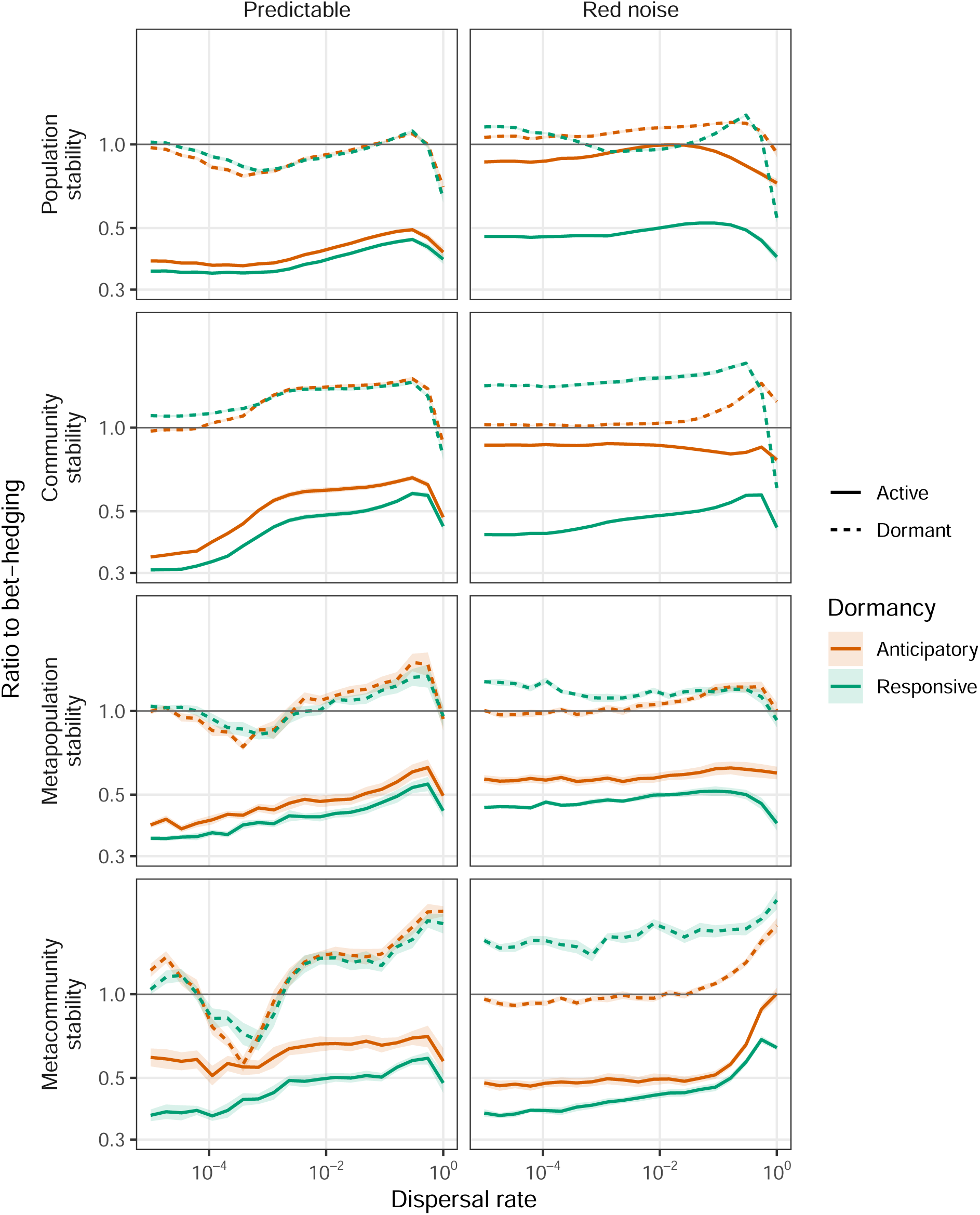
Ratios of stability components for environmentally cued dormancy relative to bet-hedging dormancy with the same realized emergence, separately calculated for active and dormant portions of the metacommunity. Values above 1 indicate that cued dormancy was more stabilizing than bet-hedging dormancy, while values below 1 indicate the opposite. In general, cued dormancy reduced stability in the active components of the metacommunity at every scale, relative to bet hedging. However, cues conferred relatively more stability across the dormant metacommunity, especially for community and metacommunity stability. In addition, cues increased stability in dormant components of populations, metapopulations, and metacommunities at higher dispersal rates, depending on type of cue and environmental regime. Lines show means and ribbons ±1 SE across 10 replicates, for spatially asynchronous patches and the dispersal kernel (*k* = 0.1).

Finally, the stabilizing advantage of bet-hedging dormancy, over both no dormancy and cued dormancy, was robust to variation in mean emergence, responsiveness to cues, and niche breadth (Fig. S7). The exception was low survival in the seed bank (*s* = 0.80), under which bet-hedging dormancy at *g̅* = 0.1 destabilized metacommunities relative to no dormancy (Fig. S7A), and cued dormancy was several-fold more stabilizing than bet hedging (Fig. S7B). Broadening niches to *σ* = 0.15 also weakened the stabilizing effect of every dormancy strategy (Fig. S7A).

## Discussion

Bet-hedging dormancy conferred higher stability than environmentally cued dormancy across all levels of biological organization and dispersal rates within the active portion of the metacommunity, but cued dormancy more strongly stabilized dormant portions of the metacommunity, particularly at elevated dispersal rates and in red noise environments. All dormancy strategies maintained species diversity across spatial scales, but bet-hedging dormancy was unable to counteract dispersal-induced diversity loss (Mouquet & Loreau 2003) arising from (meta)population growth rate variation (Figs. 2–3). Environmentally cued dormancy made active populations less stable than bet hedging did, because tracking environmental fluctuations induces population fluctuations. However, cued dormancy stabilized communities and metacommunities by facilitating temporal niche partitioning and species asynchrony, and promoting spatial asynchrony at high dispersal rates (Figs. 4–5). Thus, seed banks stabilized metacommunities through buffered growth and reduced synchrony among species and across space, but the relative importance of these mechanisms depended on dormancy strategy, dispersal rate, and environmental predictability.

Dormancy stabilized metacommunities through multiple pathways, depending on whether emergence was cued. Regardless of strategy, seed banks helped preserve metacommunity diversity across most of the dispersal gradient by buffering species’ long-term growth rates within communities (e.g., Miller *et al*. 2025), and stabilizing dynamics across scales via interactions with dispersal (Fig. 3). Without cues, bet-hedging dormancy stabilized the active metacommunity through buffered growth. With cues, dormancy made active populations more variable than bet-hedging dormancy (Fig. 4) but stabilized the seed bank instead. Cued seed banks were more stable than bet-hedging seed banks at the community level at every dispersal rate, and at the metacommunity level at most dispersal rates, whereas bet hedging was more effective at reducing population-level variability in seed bank size in predictable environments (Fig. 6). This is not surprising, as cued dormancy serves as a mechanism of temporal niche partitioning as the environment fluctuates, generating species asynchrony and temporal variability at the species level. For example, species of diaptomid copepods differ in their diapause responses to environmental degradation, becoming dormant at different times throughout the year (De Stasio 1990; Hairston *et al*. 1985). These are the conditions that should favor temporal storage effects (Chesson 2000; Johnson & Hastings 2022), and the greater stability of cued seed banks resembles a form of compensatory dynamics (sensu Gonzalez & Loreau 2009), operating as a lagged response to environmental fluctuations that affect population dynamics and propagule production in the active community. Either way, counting active and dormant individuals together, every strategy stabilized the metacommunity relative to no dormancy (Fig. S8).

Environmentally cued dormancy reduced synchrony among species and across space, which preserved beta and gamma diversity. Analogous to forms of spatial habitat selection in metacommunities (Resetarits & Silberbush 2016), cues may support temporal habitat selection that anchors populations in environmentally favorable patches aligned with their niche optima (Donohue *et al*. 2010). Consistent with this hypothesis, cues preserved beta diversity at the emergence phase even though cued banks were more spatially homogeneous than bet-hedging banks across nearly all dispersal rates (Fig. S9). Emergence under favorable conditions allowed the active metacommunity to remain spatially structured even under otherwise homogenizing dispersal (Fig. 2). In contrast to bet hedging, where emergence is environment-agnostic, cues prevent emergence from depleting the seed bank and, consequently, from causing the active community to lose alpha, beta, and gamma diversity at high dispersal rates. Thus, while bet hedging stabilizes metacommunities at high dispersal via variability reduction despite elevated spatial synchrony, cued dormancy reduces spatial synchrony despite elevated population variability.

Two simplifications of the model point to future research. First, the metacommunities modeled in this study all contained species with the same dispersal and dormancy strategies. In reality, multiple strategies are likely to co-occur. Annual plant communities of the Sonoran Desert, for example, often contain mixtures of species with bet-hedging and cued dormancy, allowing populations to predictively track favorable conditions throughout the year, while also spreading the risk through unexpected unfavorable periods (Gremer *et al*. 2016; Gremer & Venable 2014; Venable 2007). More generally, species may exist along continua of dispersal-dormancy syndromes, constrained by negative or positive covariation in the traits that confer dispersal and/or dormancy capacities (Wisnoski *et al*. 2019). Future work investigating the implications of mixed strategies, within and among species, will be important for exploring how strategies invade and displace one another in communities, and how changing strategies scale up to affect spatial and temporal coexistence mechanisms at the regional scale (e.g., Johnson & Hastings 2023). Second, the present work quantifies how strategies buffer growth and stabilize dynamics, but does not explore which strategies are optimal under different environmental and biotic conditions. Future work could build on explorations of evolutionarily stable dispersal and dormancy strategies in variable environments (e.g., Cohen & Levin 1991; Miller *et al*. 2025) to place them in a metacommunity context under different environmental regimes.

The alignment between dormancy strategies and the color of environmental variation has implications for species under global change. Red noise, which is commonly observed in nature (Tu *et al*. 2023; Vasseur & Yodzis 2004), can increase extinction risk through runs of unfavorable years, depending on how population dynamics align with noise (Heino *et al*. 2000; Lawton 1988; Mustin *et al*. 2013; Ripa & Lundberg 1996; Ruokolainen *et al*. 2009). Here, dormancy buffered (meta)population growth under red noise (Fig. 3), but noise color may also shape which dormancy strategies are favored. Theory predicts lower optimal dormancy fractions under red noise (Tuljapurkar & Istock 1993), where recent conditions provide a reliable cue for emergence. More generally, the value of a cue depends on how well it predicts upcoming conditions (Botero *et al*. 2015; Cohen 1967; Donaldson-Matasci *et al*. 2010; Tufto 2015), and evidence from annual plants suggests that lower predictability favors bet hedging (Tielbörger *et al*. 2012). However, the temporal autocorrelation of climate is changing. It has reddened in several regions (Boulton & Lenton 2015; Lenton *et al*. 2017), but projected shifts vary in direction among regions (Di Cecco & Gouhier 2018). Such shifts may generate mismatches between dormancy strategies and environments they evolved to track. In this study, responsive dormancy was no more stabilizing than bet hedging when noise lost its autocorrelation (Fig. S6), so cued strategies may lose their advantage where autocorrelation declines and gain it where autocorrelation increases.

This study demonstrates that spatial and temporal mechanisms interactively influence diversity and stability in metacommunities. Dormancy sustained local and regional diversity across most of the dispersal gradient. Bet hedging was highly stabilizing across scales (by largely reducing variability), while cues helped retain spatial structure (via localized emergence tracking environmental conditions) and counteracted spatial synchrony at high dispersal rates. In sum, dormancy, through interactions with dispersal, can confer additional spatial stabilization by regulating how synchrony and stability scale from populations and communities to the metacommunity.

## Statement of authorship

NIW conceptualized the study, developed the code, and wrote the paper.

## References

1. Abbott, K.C. (2011). A dispersal-induced paradox: synchrony and stability in stochastic metapopulations. Ecol. Lett., 14, 1158–1169.

2. Backlund, S., Stankowski, S. & Soler, R. (2026). Seeds as space-time travelers: How does evolution balance the joint benefits and trade-offs of dormancy and dispersal? Am. J. Bot., 113, e70175.

3. Botero, C.A., Weissing, F.J., Wright, J. & Rubenstein, D.R. (2015). Evolutionary tipping points in the capacity to adapt to environmental change. Proc. Natl. Acad. Sci., 112, 184–189.

4. Boulton, C.A. & Lenton, T.M. (2015). Slowing down of North Pacific climate variability and its implications for abrupt ecosystem change. Proc. Natl. Acad. Sci., 112, 11496–11501.

5. Brendonck, L., Pinceel, T. & Ortells, R. (2017). Dormancy and dispersal as mediators of zooplankton population and community dynamics along a hydrological disturbance gradient in inland temporary pools. Hydrobiologia, 796, 201–222.

6. Brown, J.S. & Venable, D.L. (1986). Evolutionary ecology of seed-bank annuals in temporally varying environments. Am. Nat., 127, 31–47.

7. Buoro, M. & Carlson, S.M. (2014). Life-history syndromes: integrating dispersal through space and time. Ecol. Lett., 17, 756–767.

8. Cáceres, C.E. (1997). Temporal variation, dormancy, and coexistence: a field test of the storage effect. Proc. Natl. Acad. Sci., 94, 9171–9175.

9. Cáceres, C.E. & Tessier, A.J. (2003). How long to rest: The ecology of optimal dormancy and environmental constraint. Ecology, 84, 1189–1198.

10. Cai, W., Liu, Y., Li, Y., Cao, M., Baskin, C.C., Baskin, J.M., et al. (2026). Joint influence of seed dormancy and dispersal syndrome on dispersal distance and range size across two climate regions. Glob. Ecol. Biogeogr., 35, e70234.

11. Cenzer, M. & M’Gonigle, L.K. (2022). Co-evolution of dormancy and dispersal in spatially auto-correlated landscapes. Evolution, 76, 2769–2777.

12. Chen, S.-C., Poschlod, P., Antonelli, A., Liu, U. & Dickie, J.B. (2020). Trade-off between seed dispersal in space and time. Ecol. Lett., 23, 1635–1642.

13. Chesson, P. (2000). Mechanisms of maintenance of species diversity. Annu. Rev. Ecol. Syst., 31, 343–366.

14. Cohen, D. (1967). Optimizing reproduction in a randomly varying environment when a correlation may exist between the conditions at the time a choice has to be made and the subsequent outcome. J. Theor. Biol., 16, 1–14.

15. Cohen, D. & Levin, S.A. (1987). The interaction between dispersal and dormancy strategies in varying and heterogeneous environments. In: Mathematical Topics in Population Biology, Morphogenesis and Neurosciences: Proceedings of an International Symposium held in Kyoto, November 10–15, 1985 (eds. Teramoto, E. & Yumaguti, M.). Springer Berlin Heidelberg, Berlin, Heidelberg, pp. 110–122.

16. Cohen, D. & Levin, S.A. (1991). Dispersal in patchy environments: the effects of temporal and spatial structure. Theor. Popul. Biol., 39, 63–99.

17. De Meester, L. (2011). A metacommunity perspective on the phylo-and biogeography of small organisms. In: Biogeography of microscopic organisms: Is everything small everywhere? (ed. Fontaneto, D.). Cambridge University Press, Cambridge, pp. 335–357.

18. De Stasio, B.T., Jr. (1989). The seed bank of a freshwater crustacean: copepodology for the plant ecologist. Ecology, 70, 1377–1389.

19. De Stasio, B.T., Jr. (1990). The role of dormancy and emergence patterns in the dynamics of a freshwater zooplankton community. Limnol. Oceanogr., 35, 1079–1090.

20. Di Cecco, G.J. & Gouhier, T.C. (2018). Increased spatial and temporal autocorrelation of temperature under climate change. Sci. Rep., 8, 14850.

21. Donaldson-Matasci, M.C., Bergstrom, C.T. & Lachmann, M. (2010). The fitness value of information. Oikos, 119, 219–230.

22. Donohue, K., Rubio de Casas, R., Burghardt, L., Kovach, K. & Willis, C.G. (2010). Germination, postgermination adaptation, and species ecological ranges. Annu. Rev. Ecol. Evol. Syst., 41, 293–319.

23. Evans, M.E.K. & Dennehy, J.J. (2005). Germ banking: bet-hedging and variable release from egg and seed dormancy. Q. Rev. Biol., 80, 431–451.

24. Evans, M.E.K., Ferrière, R., Kane, M.J. & Venable, D.L. (2007). Bet hedging via seed banking in desert evening primroses (Oenothera, Onagraceae): demographic evidence from natural populations. Am. Nat., 169, 184–194.

25. García-Roger, E.M., Serra, M. & Carmona, M.J. (2014). Bet-hedging in diapausing egg hatching of temporary rotifer populations - A review of models and new insights. Int. Rev. Hydrobiol., 99, 96–106.

26. Gonzalez, A. & Loreau, M. (2009). The causes and consequences of compensatory dynamics in ecological communities. Annu. Rev. Ecol. Evol. Syst., 40, 393–414.

27. Gremer, J.R., Kimball, S. & Venable, D.L. (2016). Within-and among-year germination in Sonoran Desert winter annuals: bet hedging and predictive germination in a variable environment. Ecol. Lett., 19, 1209–1218.

28. Gremer, J.R. & Venable, D.L. (2014). Bet hedging in desert winter annual plants: optimal germination strategies in a variable environment. Ecol. Lett., 17, 380–387.

29. Hairston, N.G., Jr., Dillon, T.A. & De Stasio, B.T., Jr. (1990). A field test for the cues of dormancy in a freshwater copepod. Ecology, 71, 2218–2223.

30. Hairston, N.G., Jr. & Munns, W.R. (1984). The timing of copepod diapause as an evolutionarily stable strategy. Am. Nat., 123, 733–751.

31. Hairston, N.G., Jr., Olds, E.J. & Munns, W.R. (1985). Bet-hedging and environmentally cued diapause strategies of diaptomid copepods. SIL Proc. 1922-2010, 22, 3170–3177.

32. Havel, J.E. & Shurin, J.B. (2004). Mechanisms, effects, and scales of dispersal in freshwater zooplankton. Limnol. Oceanogr., 49, 1229–1238.

33. Heino, M., Ripa, J. & Kaitala, V. (2000). Extinction risk under coloured environmental noise. Ecography, 23, 177–184.

34. Holyoak, M., Caspi, T. & Redosh, L.W. (2020). Integrating disturbance, seasonality, multi-year temporal dynamics, and dormancy into the dynamics and conservation of metacommunities. Front. Ecol. Evol., 8, 571130.

35. Johnson, E.C. & Hastings, A. (2022). Towards a heuristic understanding of the storage effect. Ecol. Lett., 25, 2347–2358.

36. Johnson, E.C. & Hastings, A. (2023). Coexistence in spatiotemporally fluctuating environments. Theor. Ecol., 16, 59–92.

37. Jones, N.T., Bundus, J.D., Shurin, J.B. & Rifkin, S.A. (2024). Dormancy promotes coexistence in fluctuating environments. Oikos, 2024, e10503.

38. Lamy, T., Wisnoski, N.I., Andrade, R., Castorani, M.C.N., Compagnoni, A., Lany, N., et al. (2021). The dual nature of metacommunity variability. Oikos, 130, 2078–2092.

39. Lawton, J.H. (1988). More time means more variation. Nature, 334, 563–563.

40. Legendre, P. & De Cáceres, M. (2013). Beta diversity as the variance of community data: dissimilarity coefficients and partitioning. Ecol. Lett., 16, 951–963.

41. Lennon, J.T., den Hollander, F., Wilke-Berenguer, M. & Blath, J. (2021). Principles of seed banks and the emergence of complexity from dormancy. Nat. Commun., 12, 4807.

42. Lenton, T.M., Dakos, V., Bathiany, S. & Scheffer, M. (2017). Observed trends in the magnitude and persistence of monthly temperature variability. Sci. Rep., 7, 5940.

43. Locey, K.J., Muscarella, M.E., Larsen, M.L., Bray, S.R., Jones, S.E. & Lennon, J.T. (2020). Dormancy dampens the microbial distance–decay relationship. Philos. Trans. R. Soc. B Biol. Sci., 375, 20190243.

44. López-Allendes, C., Gálvez, Á., Armengol, X., Alvado, B., Castillo-Escrivà, A., Mesquita-Joanes, F., et al. (2024). Metacommunity structures of dormant and active zooplankton in two distant mediterranean regions. Freshw. Biol., 69, 1511–1524.

45. Loreau, M. & de Mazancourt, C. (2008). Species synchrony and its drivers: neutral and nonneutral community dynamics in fluctuating environments. Am. Nat., 172, E48–E66.

46. Loreau, M. & de Mazancourt, C. (2013). Biodiversity and ecosystem stability: a synthesis of underlying mechanisms. Ecol. Lett., 16, 106–115.

47. Mayfield, M.M., Dwyer, J.M., Main, A. & Levine, J.M. (2014). The germination strategies of widespread annual plants are unrelated to regional climate. Glob. Ecol. Biogeogr., 23, 1430–1439.

48. McEvoy, P.B. (1984). Dormancy and dispersal in dimorphic achenes of tansy ragwort, Senecio jacobaea L. (Compositae). Oecologia, 61, 160–168.

49. Miller, Z.R., Vasseur, D. & Hull, P.M. (2025). Stabilisation of fluctuating population dynamics via the evolution of dormancy. Ecol. Lett., 28, e70141.

50. Mouquet, N. & Loreau, M. (2003). Community patterns in source-sink metacommunities. Am. Nat., 162, 544–557.

51. Mustin, K., Dytham, C., Benton, T.G. & Travis, J.M.J. (2013). Red noise increases extinction risk during rapid climate change. Divers. Distrib., 19, 815–824.

52. Pake, C.E. & Venable, D.L. (1996). Seed banks in desert annuals: implications for persistence and coexistence in variable environments. Ecology, 77, 1427–1435.

53. Plue, J., Calster, H.V., Auestad, I., Basto, S., Bekker, R.M., Bruun, H.H., et al. (2021). Buffering effects of soil seed banks on plant community composition in response to land use and climate. Glob. Ecol. Biogeogr., 30, 128–139.

54. R Core Team. (2026). R: a language and environment for statistical computing (manual). R Foundation for Statistical Computing, Vienna, Austria.

55. Resetarits, W.J., Jr. & Silberbush, A. (2016). Local contagion and regional compression: habitat selection drives spatially explicit, multiscale dynamics of colonisation in experimental meta-communities. Ecol. Lett., 19, 191–200.

56. Ricci, C. (2001). Dormancy patterns in rotifers. Hydrobiologia, 446, 1–11.

57. Ripa, J. & Lundberg, P. (1996). Noise colour and the risk of population extinctions. Proc. R. Soc. Lond. B Biol. Sci., 263, 1751–1753.

58. Rubio de Casas, R., Donohue, K., Venable, D.L. & Cheptou, P.-O. (2015). Gene-flow through space and time: dispersal, dormancy and adaptation to changing environments. Evol. Ecol., 29, 813–831.

59. Ruokolainen, L., Lindén, A., Kaitala, V. & Fowler, M.S. (2009). Ecological and evolutionary dynamics under coloured environmental variation. Trends Ecol. Evol., 24, 555–563.

60. Saatkamp, A., Poschlod, P. & Venable, D.L. (2014). The functional role of soil seed banks in natural communities. In: Seeds: The ecology of regeneration in plant communities (ed. Gallagher, R.S.). CABI, Boston, MA, pp. 263–295.

61. Shoemaker, W.R. & Lennon, J.T. (2018). Evolution with a seed bank: the population genetic consequences of microbial dormancy. Evol. Appl., 11, 60–75.

62. Simons, A.M. (2011). Modes of response to environmental change and the elusive empirical evidence for bet hedging. Proc. R. Soc. B Biol. Sci., 278, 1601–1609.

63. Snyder, R.E. (2006). Multiple risk reduction mechanisms: can dormancy substitute for dispersal? Ecol. Lett., 9, 1106–1114.

64. Starrfelt, J. & Kokko, H. (2012). Bet-hedging—a triple trade-off between means, variances and correlations. Biol. Rev., 87, 742–755.

65. Tielbörger, K., Petruů, M. & Lampei, C. (2012). Bet-hedging germination in annual plants: a sound empirical test of the theoretical foundations. Oikos, 121, 1860–1868.

66. Tonkin, J.D., Bogan, M.T., Bonada, N., Rios-Touma, B. & Lytle, D.A. (2017). Seasonality and predictability shape temporal species diversity. Ecology, 98, 1201–1216.

67. Tu, T., Comte, L. & Ruhi, A. (2023). The color of environmental noise in river networks. Nat. Commun., 14, 1728.

68. Tufto, J. (2015). Genetic evolution, plasticity, and bet-hedging as adaptive responses to temporally autocorrelated fluctuating selection: A quantitative genetic model. Evolution, 69, 2034–2049.

69. Tuljapurkar, S. & Istock, C. (1993). Environmental uncertainty and variable diapause. Theor. Popul. Biol., 43, 251–280.

70. Vandvik, V., Klanderud, K., Meineri, E., Måren, I.E. & Töpper, J. (2016). Seed banks are biodiversity reservoirs: species-area relationships above versus below ground. Oikos, 125, 218–228.

71. Vasseur, D.A. & Yodzis, P. (2004). The color of environmental noise. Ecology, 85, 1146–1152.

72. Venable, D.L. (2007). Bet hedging in a guild of desert annuals. Ecology, 88, 1086–1090.

73. Venable, D.L. & Brown, J.S. (1988). The selective interactions of dispersal, dormancy, and seed size as adaptations for reducing risk in variable environments. Am. Nat., 131, 360–384.

74. Venable, D.L. & Lawlor, L. (1980). Delayed germination and dispersal in desert annuals: escape in space and time. Oecologia, 46, 272–282.

75. Viana, D.S., Santamaría, L. & Figuerola, J. (2016). Migratory birds as global dispersal vectors. Trends Ecol. Evol., 31, 763–775.

76. Wang, S., Haegeman, B. & Loreau, M. (2015). Dispersal and metapopulation stability. PeerJ, 3, e1295.

77. Wang, S., Lamy, T., Hallett, L.M. & Loreau, M. (2019). Stability and synchrony across ecological hierarchies in heterogeneous metacommunities: linking theory to data. Ecography, 42, 1200–1211.

78. Wang, S. & Loreau, M. (2014). Ecosystem stability in space: *α*, *β* and *γ* variability. Ecol. Lett., 17, 891–901.

79. Wang, S. & Loreau, M. (2016). Biodiversity and ecosystem stability across scales in metacommunities. Ecol. Lett., 19, 510–518.

80. Wilcox, K.R., Tredennick, A.T., Koerner, S.E., Grman, E., Hallett, L.M., Avolio, M.L., et al. (2017). Asynchrony among local communities stabilises ecosystem function of metacommunities. Ecol. Lett., 20, 1534–1545.

81. Willis, C.G., Baskin, C.C., Baskin, J.M., Auld, J.R., Venable, D.L., Cavender-Bares, J., et al. (2014). The evolution of seed dormancy: environmental cues, evolutionary hubs, and diversification of the seed plants. New Phytol., 203, 300–309.

82. Wisnoski, N.I., Andrade, R., Castorani, M.C.N., Catano, C.P., Compagnoni, A., Lamy, T., et al. (2023). Diversity–stability relationships across organism groups and ecosystem types become decoupled across spatial scales. Ecology, 104, e4136.

83. Wisnoski, N.I., Leibold, M.A. & Lennon, J.T. (2019). Dormancy in metacommunities. Am. Nat., 194, 135–151.

84. Wisnoski, N.I. & Shoemaker, L.G. (2022). Seed banks alter metacommunity diversity: the interactive effects of competition, dispersal and dormancy. Ecol. Lett., 25, 740–753.

