## Supplemental Information for "Dormancy strategy, dispersal, and environmental predictability regulate metacommunity diversity and stability across scales"


Nathan I. Wisnoski
Department of Biological Sciences
Mississippi State University
Mississippi State, MS 39762
nathan.wisnoski@msstate.edu
ORCID: 0000-0002-2929-5231


This supplement provides methods for the decomposition of stability into synchrony and variability pathways (Section S1), an explanation of how cued and bet-hedging dormancy were compared at equal realized emergence fractions (Section S2), and a list of the software packages used in this analysis (Section S3), followed by the supplementary figures referenced in the main text (Figs. S1–S9).

#### S1 Supplementary methods: pathways of stability

To quantify the pathways through which dormancy altered metacommunity stability, I decomposed differences in metacommunity stability into contributions from population stability, asynchrony among species, and asynchrony among patches. The stability partition is multiplicative: metacommunity variability equals local population variability scaled by synchrony among species and by synchrony among patches. Importantly, the two synchrony terms can be applied in either order. From the definitions of the terms in the main text, metacommunity variability is the product of local population variability, synchrony among species within communities, and synchrony among communities across patches, or equivalently the product of local population variability, synchrony among patches for each species, and synchrony among species across the metacommunity:

$$CV_{C,R} = CV_{S,L}\,\phi_{S \to C,L}\,\phi_{C,L \to R} = CV_{S,L}\,\phi_{S,L \to R}\,\phi_{S \to C,R}. \tag{S1}$$

For example, because $\phi_{S \to C,L} = CV_{C,L}/CV_{S,L}$ and $\phi_{C,L \to R} = CV_{C,R}/CV_{C,L}$, the first product is $CV_{S,L} \cdot \frac{CV_{C,L}}{CV_{S,L}} \cdot \frac{CV_{C,R}}{CV_{C,L}} = CV_{C,R}$.

Because stability is the inverse of variability ($1/CV$), and the inverse of each synchrony term ($1/\phi$) measures asynchrony, inverting Eq. S1 expresses metacommunity stability as the product of local population stability and two asynchrony terms. Taking logarithms then converts each product into a sum, giving two additive expressions for metacommunity stability, one for each order of aggregation:

$$\log \frac{1}{CV_{C,R}} = \log \frac{1}{CV_{S,L}} + \log \frac{1}{\phi_{S \to C,L}} + \log \frac{1}{\phi_{C,L \to R}} \qquad \text{(species aggregated first)}, \tag{S2}$$

$$\log \frac{1}{CV_{C,R}} = \log \frac{1}{CV_{S,L}} + \log \frac{1}{\phi_{S,L \to R}} + \log \frac{1}{\phi_{S \to C,R}} \qquad \text{(patches aggregated first)}. \tag{S3}$$

Both orders share the population term, but they measure each synchrony at a different scale. Aggregating species first measures synchrony among species within local communities ($\phi_{S \to C,L}$), then synchrony among patches for whole communities ($\phi_{C,L \to R}$); aggregating patches first measures synchrony among patches for each species ($\phi_{S,L \to R}$), then synchrony among species across the metacommunity ($\phi_{S \to C,R}$). Averaging Eqs. S2 and S3 therefore assigns each pathway the mean of its two measurements, and yields an expression that does not depend on the order chosen,

$$
\begin{aligned}
\log \frac{1}{CV_{C,R}} = {} & \log \frac{1}{CV_{S,L}} + \tfrac{1}{2} \left( \log \frac{1}{\phi_{S \to C,L}} + \log \frac{1}{\phi_{S \to C,R}} \right) \\
& + \tfrac{1}{2} \left( \log \frac{1}{\phi_{C,L \to R}} + \log \frac{1}{\phi_{S,L \to R}} \right).
\end{aligned}
\tag{S4}
$$

Consequently, the difference in metacommunity stability between any two simulations, denoted $\Delta$, is the sum of the differences in its components,

$$
\begin{aligned}
\Delta \log \frac{1}{CV_{C,R}} = {} & \underbrace{\Delta \log \frac{1}{CV_{S,L}}}_{\text{population stability}} + \underbrace{\tfrac{1}{2} \left( \Delta \log \frac{1}{\phi_{S \to C,L}} + \Delta \log \frac{1}{\phi_{S \to C,R}} \right)}_{\text{asynchrony among species}} \\
& + \underbrace{\tfrac{1}{2} \left( \Delta \log \frac{1}{\phi_{C,L \to R}} + \Delta \log \frac{1}{\phi_{S,L \to R}} \right)}_{\text{asynchrony among patches}}.
\end{aligned}
\tag{S5}
$$

In the main text, I applied this decomposition to compare each dormancy strategy with no dormancy, and each cued strategy against bet-hedging dormancy with the same realized emergence (Section S2), using simulations paired by replicate, environmental regime, and dispersal rate; results are shown in Figs. S4 and S5. Exponentiating each term gives the fold change in metacommunity stability attributable to that pathway, and values greater than 1 indicate that a pathway increased stability. The three fold changes multiply to the total change, so the decomposition identifies which pathway contributed most to a difference in stability.

### S2 Supplementary methods: equal realized emergence

Because cued species emerged mostly when conditions favored them, cued seed banks had realized emergence fractions that differed from their mean emergence fraction ($\overline{g} = 0.1$), whereas bet-hedging seed banks had realized emergence fractions near $\overline{g}$. To compare the added stability associated with cued dormancy over bet-hedging dormancy, I compared cued dormancy to bet-hedging dormancy at a fixed fraction that matched the realized emergence with cues. This comparison also accounts for any size differences in seed banks across strategies.

To control for seed bank size and isolate the effects of timing due to cues, I simulated bet-hedging seed banks at eight mean emergence fractions ($\overline{g}$ = 0.05, 0.075, 0.1, 0.125, 0.15, 0.175, 0.2, and 0.25) that spanned the realized emergence range of cued runs. I then compared each cued run with a bet hedger at the same realized emergence. Realized emergence was measured as the total number of active individuals divided by the total propagule pool, summed over species, patches, and time. To compare with the equivalent bet hedger, the response at the realized emergence was interpolated from the nearest two bet-hedging runs within the same replicate and parameter combination. Interpolation was linear on a log scale to retain the decomposition in Eq. S5. These comparisons are shown in main-text Fig. 6 and in Figs. S3, S5, and S6.

### S3 Supplementary methods: software

Simulations and analyses were run in R version 4.6.1 (2026-06-24) (R Core Team 2026). Simulations were run in parallel with foreach 1.5.2 and doParallel 1.0.17 (Microsoft Corporation & Weston 2022b, a). Simulation output was processed with dplyr 1.2.1, tidyr 1.3.2, tibble 3.3.1, readr 2.2.0, and here 1.0.2 (Müller 2025; Müller & Wickham 2026; Wickham *et al.* 2025b, 2026a, b), and community matrices were Hellinger-transformed for beta diversity with vegan 2.7-6 (Oksanen *et al.* 2026). Figures were drawn with ggplot2 4.0.3, scales 1.4.0, and patchwork 1.3.2 (Pedersen 2025; Wickham 2016; Wickham *et al.* 2025a).

### References


Microsoft Corporation & Weston, S. (2022a). *doParallel: Foreach Parallel Adaptor for the 'parallel' Package*. R package version 1.0.17. https://doi.org/10.32614/CRAN.package.doParallel.

Microsoft Corporation & Weston, S. (2022b). *foreach: Provides Foreach Looping Construct*. R package version 1.5.2. https://doi.org/10.32614/CRAN.package.foreach.

Müller, K. (2025). *here: A Simpler Way to Find Your Files*. R package version 1.0.2. https://doi.org/10.32614/CRAN.package.here.

Müller, K. & Wickham, H. (2026). *tibble: Simple Data Frames*. R package version 3.3.1. https://doi.org/10.32614/CRAN.package.tibble.

Oksanen, J., Simpson, G.L., Blanchet, F.G., Kindt, R., Legendre, P., Minchin, P.R., *et al.* (2026). *vegan: Community Ecology Package*. R package version 2.7-6. https://doi.org/10.32614/CRAN.package.vegan.

Pedersen, T.L. (2025). *patchwork: The Composer of Plots*. R package version 1.3.2. https://doi.org/10.32614/CRAN.package.patchwork.

R Core Team. (2026). *R: A language and environment for statistical computing*. R Foundation for Statistical Computing, Vienna, Austria. https://doi.org/10.32614/R.manuals.

Wickham, H. (2016). *ggplot2: Elegant Graphics for Data Analysis*. Springer-Verlag New York. https://ggplot2.tidyverse.org.

Wickham, H., François, R., Henry, L., Müller, K. & Vaughan, D. (2026a). *dplyr: A Grammar of Data Manipulation*. R package version 1.2.1. https://doi.org/10.32614/CRAN.package.dplyr.

Wickham, H., Hester, J. & Bryan, J. (2026b). *readr: Read Rectangular Text Data*. R package version 2.2.0. https://doi.org/10.32614/CRAN.package.readr.

Wickham, H., Pedersen, T.L. & Seidel, D. (2025a). *scales: Scale Functions for Visualization*. R package version 1.4.0. https://doi.org/10.32614/CRAN.package.scales.

Wickham, H., Vaughan, D. & Girlich, M. (2025b). *tidyr: Tidy Messy Data*. R package version 1.3.2. https://doi.org/10.32614/CRAN.package.tidyr.

### Supplementary figures

All figures show simulations from the main sweep, except the sensitivity analyses (Fig. S7), which were run separately. All simulations used a dispersal kernel exponent of $k = 0.1$. Unless stated otherwise, lines are means and ribbons are $\pm 1$ SE over 10 replicates, and ratios are computed within pairs of runs that share a replicate, environmental regime, and dispersal rate.

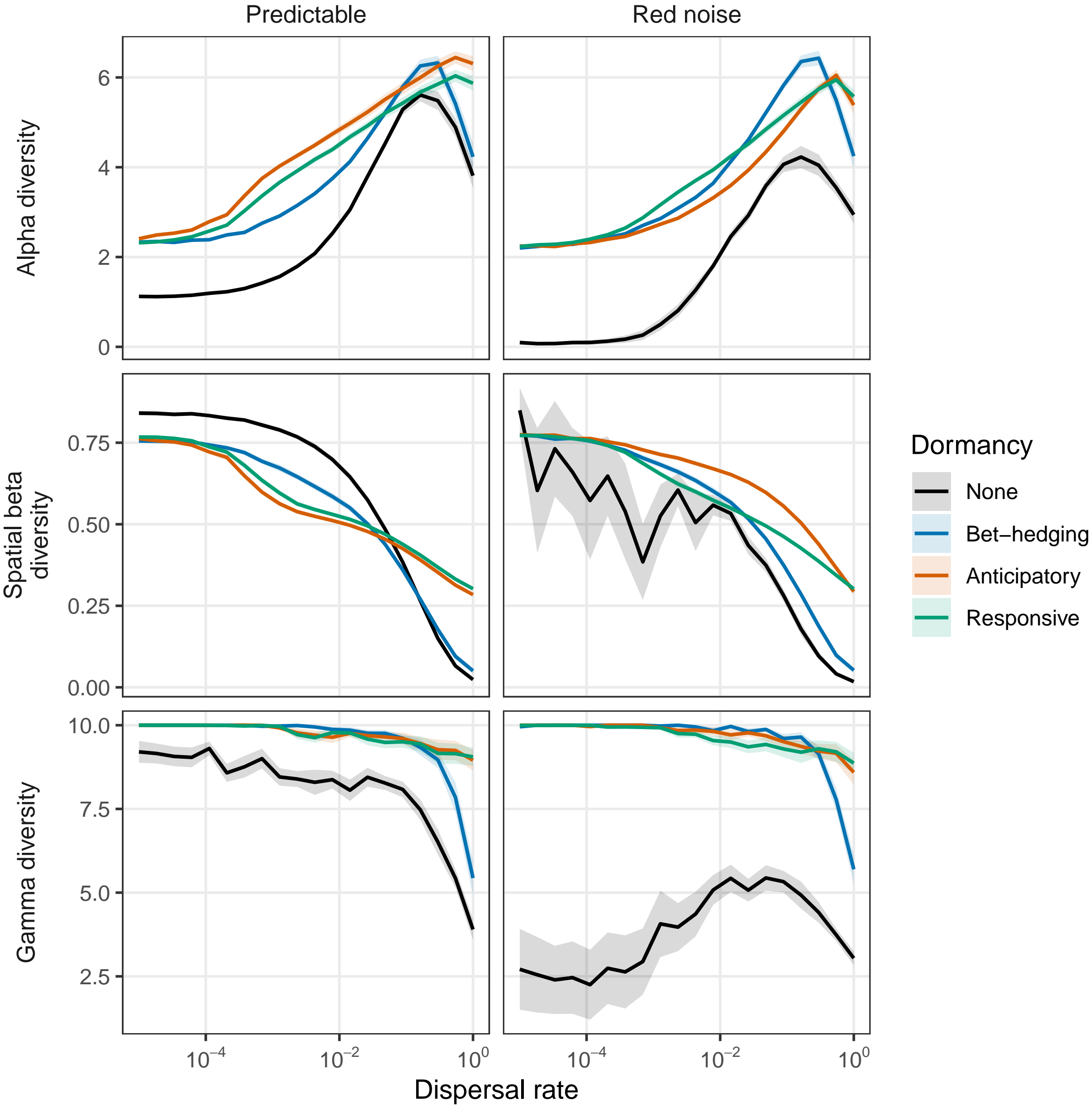


**Figure S1.** Diversity in metacommunities with spatially synchronous environments, as main-text Fig. 2. All patches shared the same phase of the environmental cycle, and noise was correlated across the landscape (correlation length 5000). Under red noise, metacommunities without dormancy had lower alpha, beta, and gamma diversity than with asynchronous patches, whereas seed banks maintained diversity across the dispersal gradient.

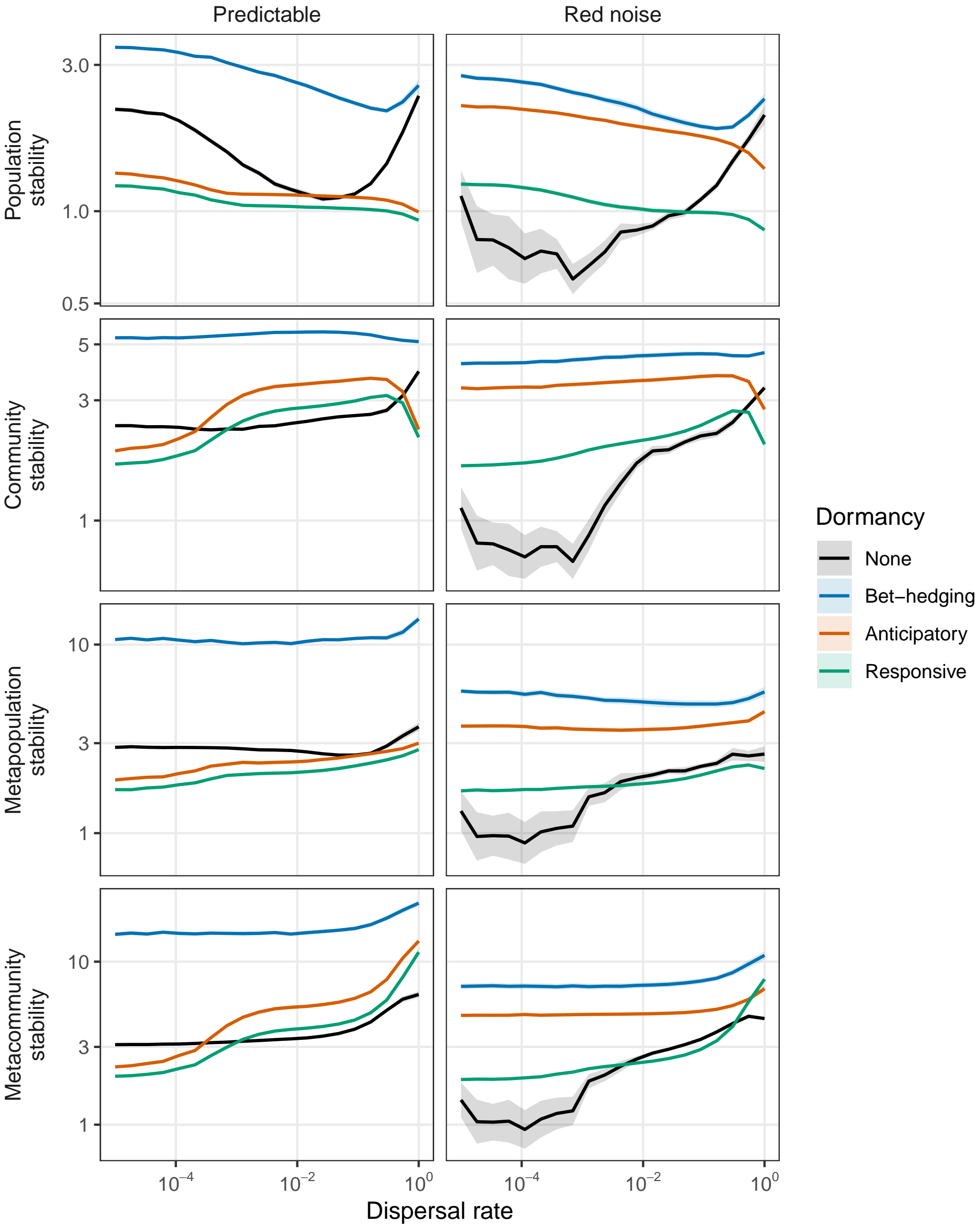


**Figure S2.** Stability of the active community at the population, community, metapopulation, and metacommunity levels with spatially synchronous environments, as main-text Fig. 4. Without spatial asynchrony in the environment, metacommunity stability was several-fold to an order of magnitude lower than with asynchronous patches, and the cost of responsive dormancy relative to bet-hedging dormancy with the same realized emergence was larger (roughly a third of the bet hedger's stability, against about half with asynchronous patches). Stability is undefined for runs that lost every species (a third of runs without dormancy at low dispersal rates under red noise), so those means are conditional on the runs that persisted.

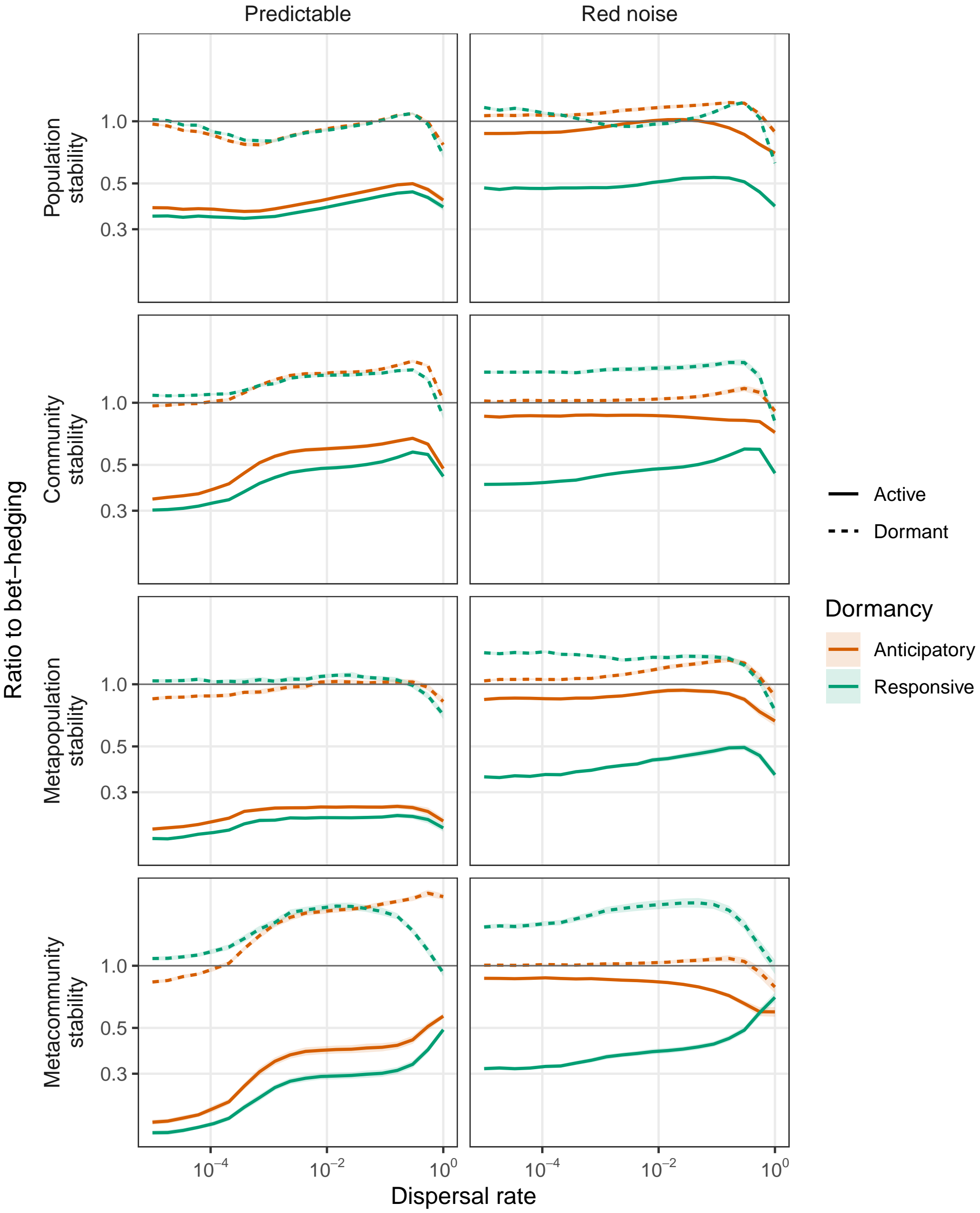


**Figure S3.** Stability of cued dormancy relative to bet-hedging dormancy with the same realized emergence, in the active and dormant communities with spatially synchronous environments, as main-text Fig. 6. As with asynchronous patches, bet-hedging dormancy was more stabilizing in the active community; in predictable environments, cued dormancy stabilized the dormant metacommunity more strongly than with asynchronous patches.

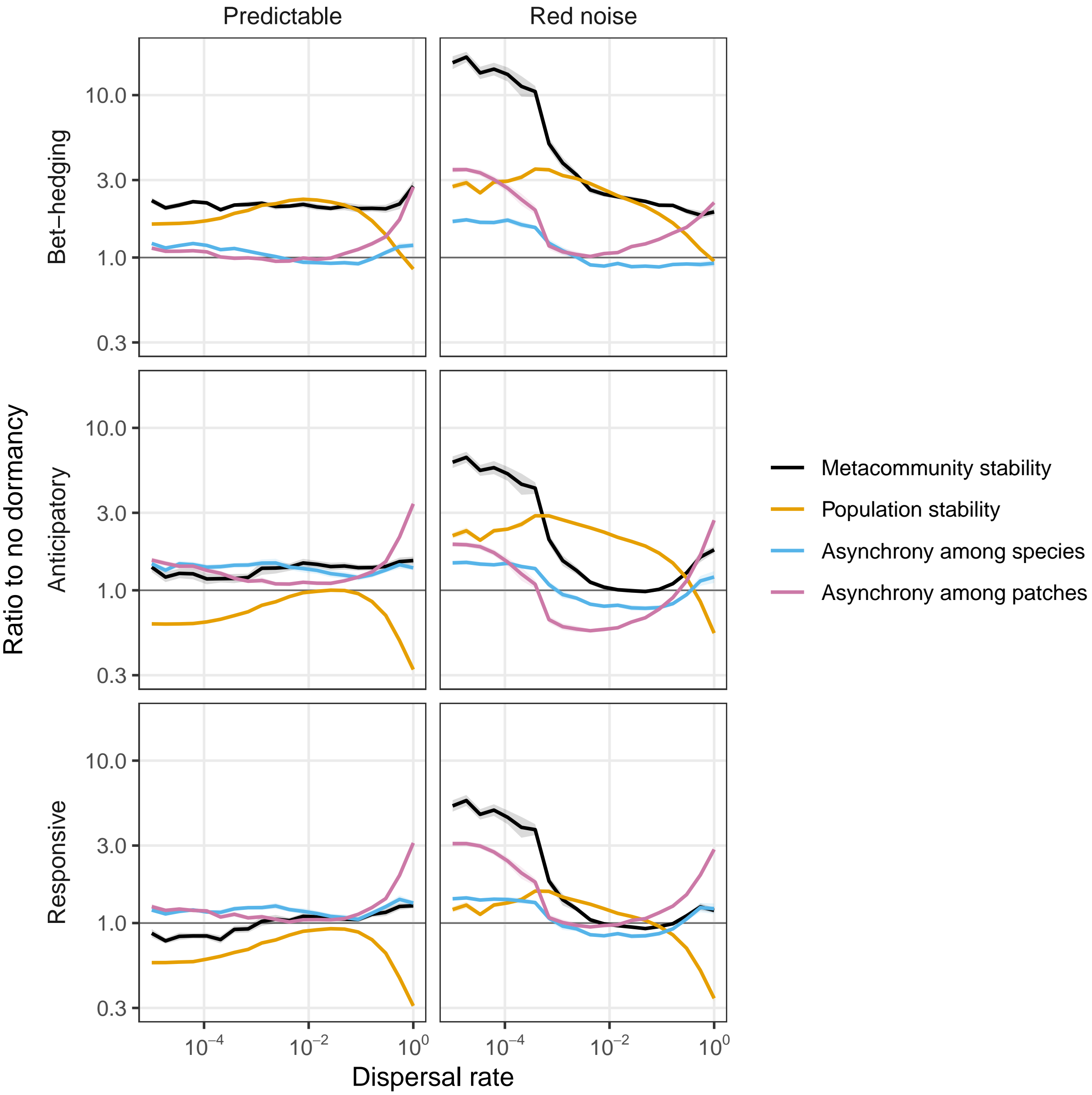


**Figure S4.** Pathways of metacommunity stability for each dormancy strategy relative to no dormancy, in the active community with spatially asynchronous environments (Eq. S5). Terms are fold changes, and values above 1 indicate a gain in stability through that pathway. Bet-hedging dormancy stabilized metacommunities mainly by stabilizing populations, except at the highest dispersal rates, where asynchrony among patches contributed more; in predictable environments, cued dormancy stabilized metacommunities through asynchrony among species and among patches, despite reducing population stability.

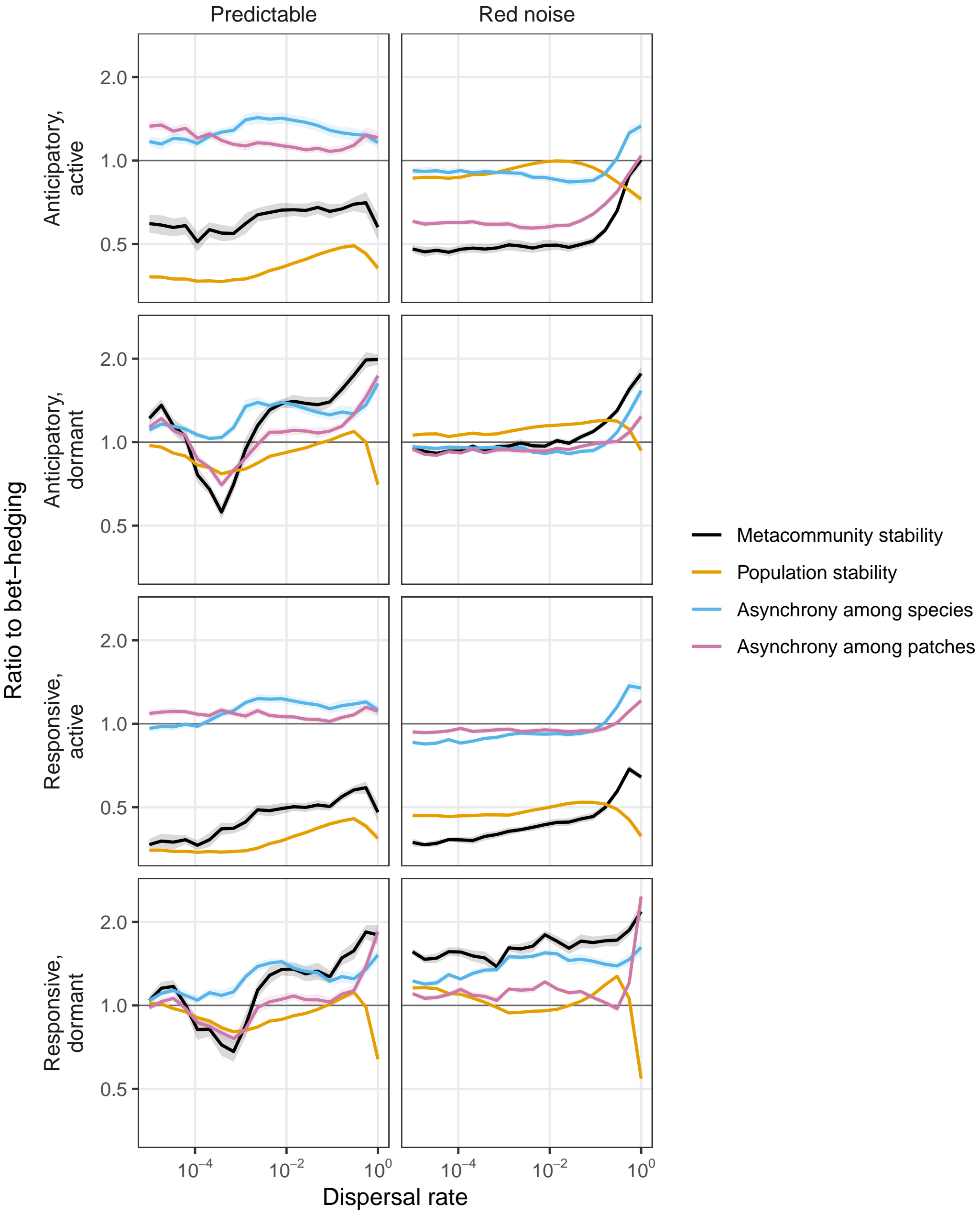



**Figure S5.** Pathways of metacommunity stability for cued dormancy relative to bet-hedging dormancy with the same realized emergence, in the active and dormant communities with spatially asynchronous environments (Eq. S5). In the active community, cued dormancy reduced metacommunity stability mainly by reducing population stability, except for anticipatory dormancy under red noise, which lost more through asynchrony among patches. In the dormant community, cued dormancy increased asynchrony among species at a cost to population stability in predictable environments, and seed banks became more stable than with bet hedging at higher dispersal rates, once asynchrony outweighed the loss of population stability.

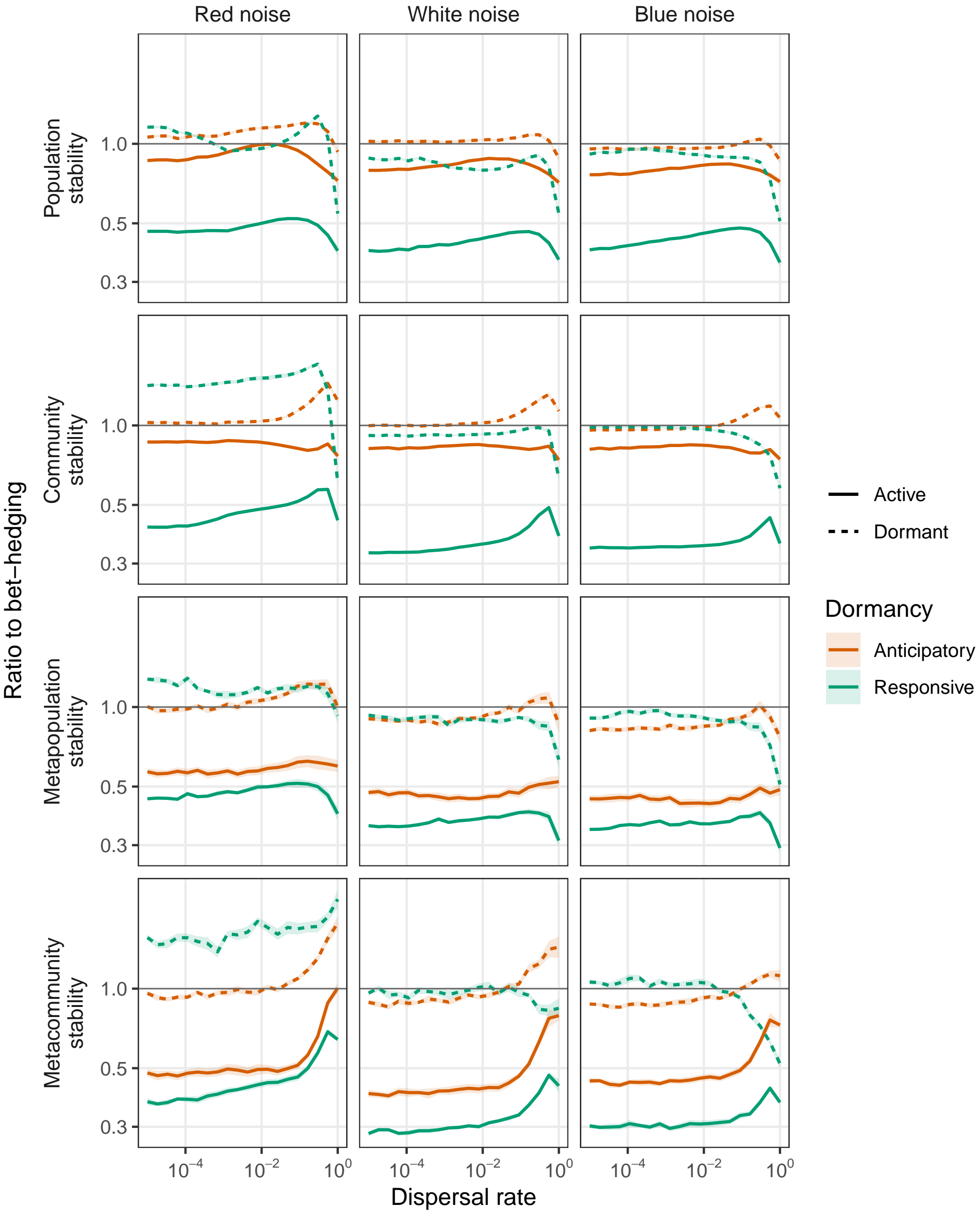



**Figure S6.** Stability of cued dormancy relative to bet-hedging dormancy with the same realized emergence, in the active and dormant communities under red ($a = 0.6$), white ($a = 0$), and blue ($a = -0.6$) noise; the red noise column repeats main-text Fig. 6. Red noise carried the previous time step's conditions forward, so the cue of responsive dormancy predicted upcoming favorability. Under white and blue noise it did not, and responsive seed banks lost their advantage over bet-hedging seed banks, becoming roughly as stable as them, whereas under red noise they were up to about twice as stable. Anticipatory dormancy, whose cue excludes the noise, responded similarly across noise colors.

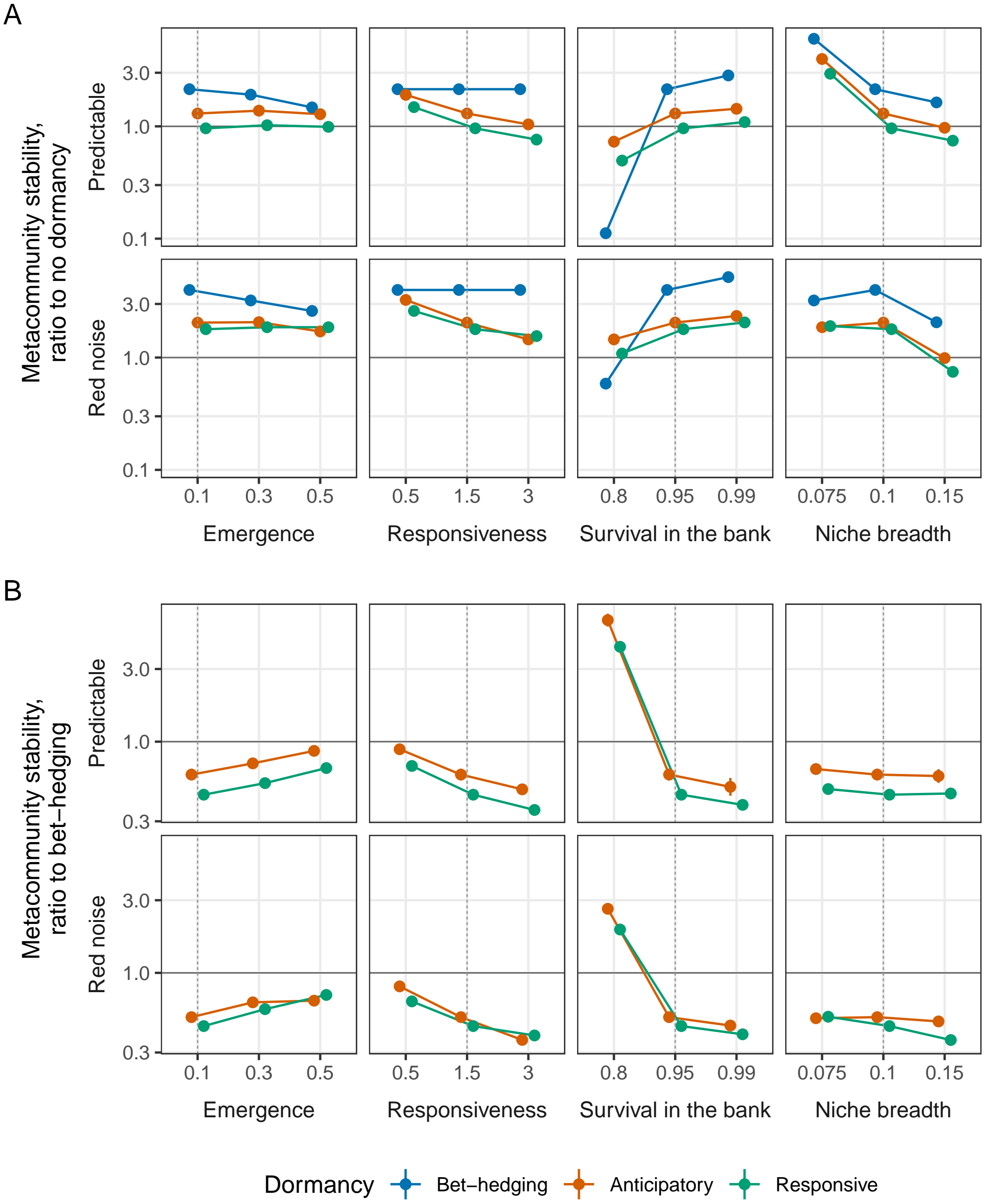


**Figure S7.** Sensitivity of the effect of dormancy on metacommunity stability to the parameters held fixed in the main simulations: mean emergence fraction ($\overline{g}$), responsiveness of cued dormancy ($\beta$), survival in the seed bank ($s$), and niche breadth ($\sigma$). (A) Each dormancy strategy relative to no dormancy. (B) Cued dormancy relative to bet-hedging dormancy at the same mean emergence fraction. Each parameter was varied independently from its main value (dotted lines) in a separate sweep with 5 replicates and 10 dispersal rates, using the same random seeds as the main simulations, so that every parameter set was run on the same draws. Points are geometric means of paired ratios, averaged over the dispersal gradient within each replicate. Bars are $\pm 1$ SE over replicates. Bet-hedging dormancy was more stabilizing than cued dormancy except when survival in the seed bank was low ($s = 0.80$).

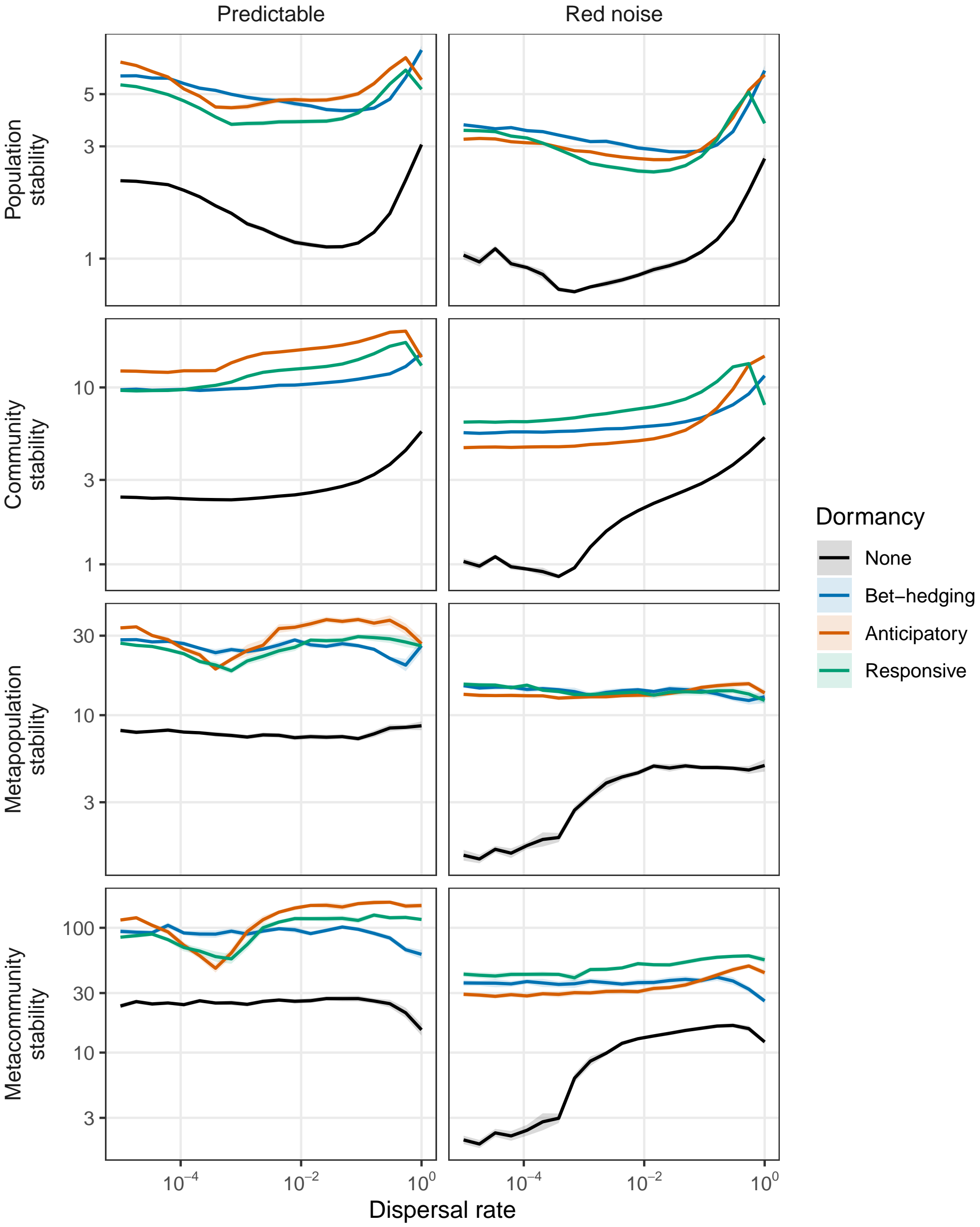


**Figure S8.** Stability of active and dormant individuals combined at the population, community, metapopulation, and metacommunity levels, for each dormancy strategy and for metacommunities without dormancy (for which active and dormant individuals combined are the active community). With a seed bank, communities and metacommunities were several-fold more stable than without dormancy, and up to an order of magnitude more stable under red noise at low dispersal rates. Relative to the active community alone, the seed bank raised metacommunity stability several-fold for cued dormancy, but much less for bet-hedging dormancy.

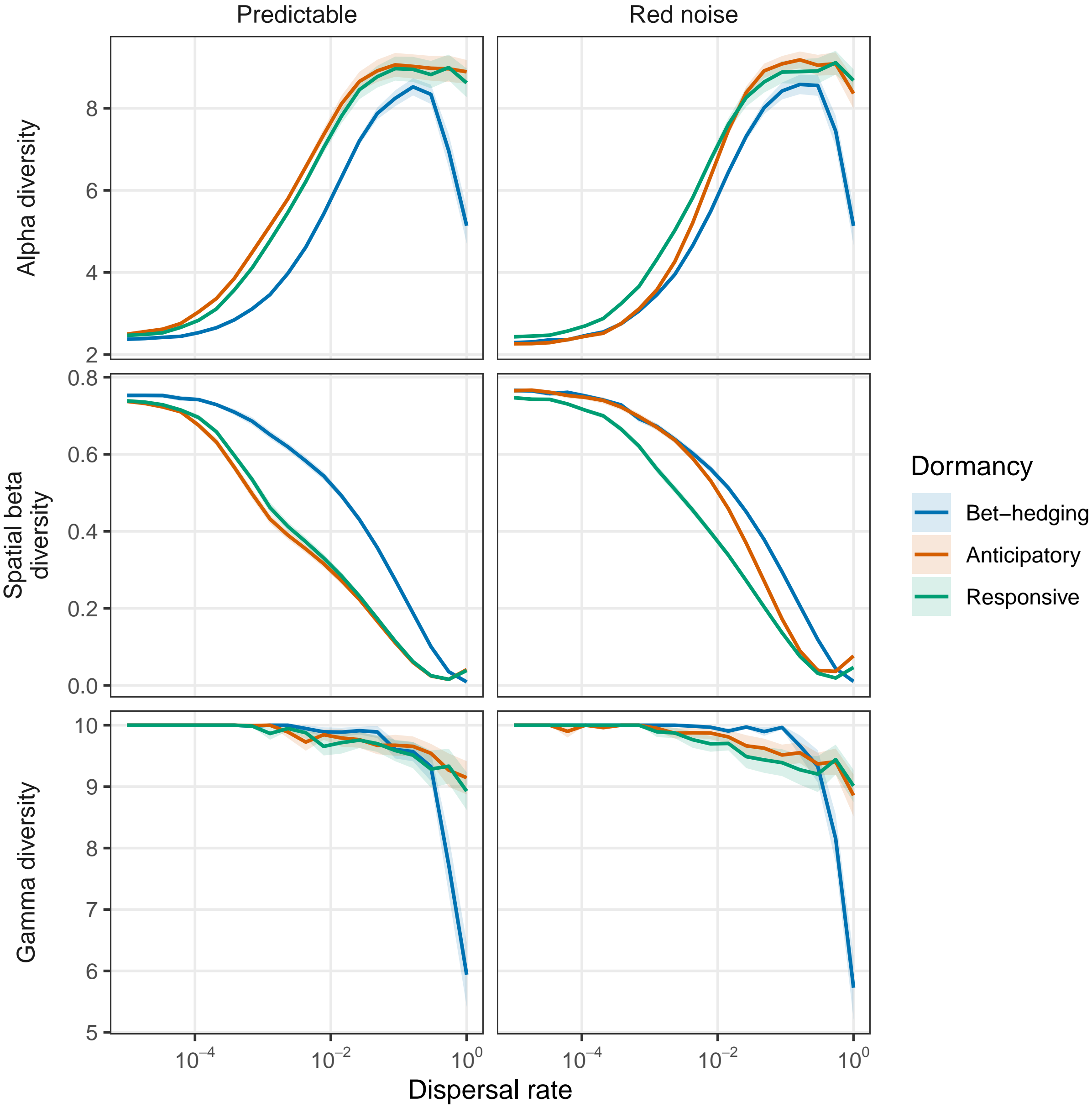



**Figure S9.** Diversity of the dormant community (seed bank), as main-text Fig. 2 for the active community. Cued seed banks were more spatially homogeneous than bet-hedging seed banks across nearly all dispersal rates, but retained higher alpha diversity.
